# A congruence transformation enables scalable animal-space genomic evaluation

**DOI:** 10.64898/2026.12.23.776575

**Authors:** Xidi Yang, Songlin Wang, Yumei Xian, Liangyu Zhu, Sifan Chen, Yiting Yang, Yihui Liu, Ye Zhao, Yan Wang, Xiaofeng Zhou, Xuewei Li, Xiaotian Qiu, Mailin Gan, Li Zhu, Linyuan Shen

## Abstract

Joint breeding programmes must combine phenotype, pedigree and genotype data across owners, yet full-pedigree multi-trait single-step genomic evaluation remains difficult to run routinely because conventional animal-space formulations require dense genomic-inverse operations. We present Inversion-Free-BLUP (IF-BLUP), a congruence-transformed formulation that, for a positive-definite genomic working matrix and under stated identifiability conditions, avoids explicit genomic-inverse construction while yielding a symmetric system suitable for preconditioned conjugate gradients. In Sichuan’s provincial joint genetic-evaluation system, IF-BLUP completed a three-trait full-pedigree single-step genomic BLUP (ssGBLUP) analysis of the assembled source data in 109 min with 316.31 GB peak memory, and of a three-generation traced pedigree of 283,412 animals in 8.00 min with 15.10 GB. Breeding values on the traced subset agreed with established software (Pearson r = 0.99964–0.99975 with HIBLUP; 0.97787– 0.98100 with BLUPF90). Controlled benchmarks and convergence analyses show that performance gains were model- and configuration-dependent, and that IF-BLUP expands the tractable range of this model class.

## 1. Introduction

Joint genomic evaluation is becoming recurrent breeding infrastructure: phenotypes, pedigrees and genotypes must be integrated across owners and updated on a schedule that can inform selection decisions. BLUP and genomic selection provide the statistical foundation for this transition(*1–8*), but operational value also depends on whether analyses can accommodate growing pedigrees, uneven genotyping, multiple traits and cross-enterprise data governance(*9–13*). National and industry-led programmes across cattle, sheep and pigs illustrate that this is a general systems problem rather than a species-specific benchmark(*14–19*). The relevant computational question is therefore not only whether a model can be solved once, but whether the intended model can be run repeatedly without restructuring the data or the evaluation.

This requirement is especially demanding when an evaluation must retain non-genotyped relatives, propagate genomic information through the full pedigree and analyse correlated traits jointly. The Sichuan case provides an application-scale setting in which enterprise-contributed pedigree, phenotype and genotype records are assembled centrally for joint genetic evaluation(*9–11, 20*). The consortium therefore tests whether the target statistical model can be completed within a routine breeding-decision window, not merely whether a solver can process an isolated benchmark matrix.

Single-step genomic BLUP (ssGBLUP) is well suited to this task because it combines pedigree, phenotype and genotype information in one animal-space system and propagates genomic information to genotyped and non-genotyped animals(*21–24*). Its conventional implementation, however, introduces dense operations involving the genomic relationship matrix and pedigree submatrices(*24, 25*). These costs increase with the number of genotyped animals and are amplified when trait-covariance structures expand the mixed-model equations(*19, 22–25*). At consortium scale, the resulting computational burden can force practical departures from the intended analysis, including pedigree truncation, separate single-trait runs, partitioned populations or hardware-specific workflows(*19, 25*).

Existing scalable methods make different, useful trade-offs. APY and related approaches reduce animal-space cost through lower-dimensional or sparse approximations to genomic inverse operations(*26, 27*); optimized mixed-model software improves throughput through matrix and solver engineering(*28–31*); and ssSNPBLUP and related formulations move the computation to marker space(*12, 32–36*). These approaches can be preferable for many production settings, including models with genetic groups or metafounders(*37, 38*). Woodbury-based ssGTBLUP evaluates genomic-inverse products implicitly within the original animal-space equations; here we examine a different algebraic route based on a same-dimension congruence transformation and products with the genomic working matrix itself.

Earlier inversion-free animal-space formulations established that explicit genomic inverse terms could be removed algebraically(*39–41*), but some of the resulting systems are augmented, nonsymmetric or indefinite and are poorly matched to routine PCG solvers(*42, 43*). Reduced-rank formulations provide exact solutions for singular genomic relationships in a different parameterization(*44*). We therefore use a reparameterization with explicit conditions under which solution equivalence, equation dimension, symmetry and positive definiteness are retained.

Here we develop IF-BLUP, a congruence-transformed animal-space ssGBLUP formulation. For a positive-definite genomic working matrix and under the stated model-identifiability conditions, the transformation avoids explicit genomic inverse construction while retaining a PCG-compatible system. We distinguish the algebraic properties of the formulation, implementation-level numerical concordance on common data, computational performance across model classes and application-scale analysis using data from Sichuan’s provincial joint genetic-evaluation system. IF-BLUP expands the tractable range of full-pedigree multi-trait animal-space ssGBLUP.

## 2. Materials and methods

### 2.1 IF-BLUP framework

#### 2.1.1 Model and ssGBLUP equations

The univariate linear mixed model serves as the foundation of genomic evaluation:

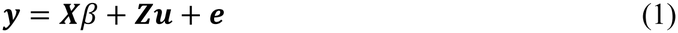

where y is the vector of phenotypic observations, X and Z are design matrices for fixed and random effects, *β* is the vector of fixed effects, 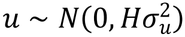 is the vector of breeding values, and 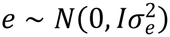 is the vector of residuals. The corresponding mixed model equations (MME) are:

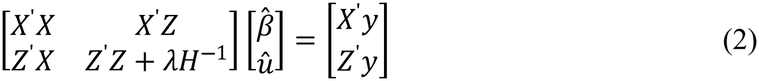

where λ = σ_e_^2^/σ_u_^2^ is the variance ratio. The combined relationship matrix H integrates pedigree relationships (A matrix) and the effective genomic working matrix G_b_. The same G_b_ is used in the conventional target equations and in the congruence transformation below. Partitioning individuals into those without genotypes (group 1) and those with genotypes (group 2), the H matrix can be expressed as:

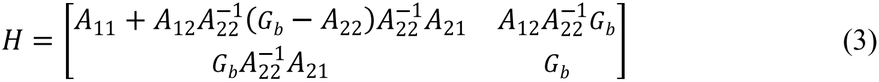

By the properties of inverse matrices, *H*^*−1*^ can be written compactly as:

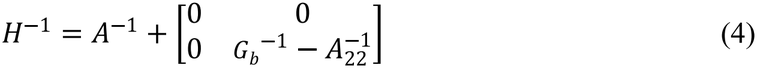

In conventional ssGBLUP, computing the inverse of the effective genomic working matrix G_b_ explicitly constitutes the principal computational bottleneck, scaling as O(n^3^) in the number of genotyped individuals n.

#### 2.1.2 Transformation eliminating G^−1^

Substituting Eq. 4 into the mixed-model equations gives the conventional ssGBLUP system *Cx = b* shown in Eq. 5. We remove explicit products with the genomic inverse by a change of variables and a congruence transformation of this same system.

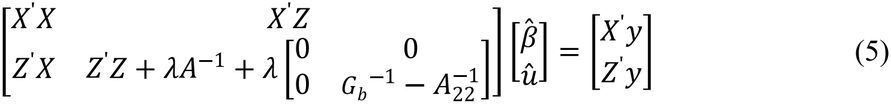

Let k = λ, and order the breeding values as u = (u_1_^T^, u_2_^T^)^T^, where subscripts 1 and 2 denote non-genotyped and genotyped animals, respectively. Accordingly, write Z = [Z_1_ Z_2_] and partition the sparse inverse pedigree relationship matrix A^−1^ into blocks A^11^, A^12^, A^21^ and K_22_, where K_22_ = (A^−1^)_22_.

Here, K_22_ is the genotyped-animal block of A^−1^, whereas A_22_^−1^ is the inverse of the corresponding block of A; these are different operators. Let G_b_ denote the same effective genomic working matrix in the conventional target equations and in the transformation below. Define the pedigree contribution B as follows:

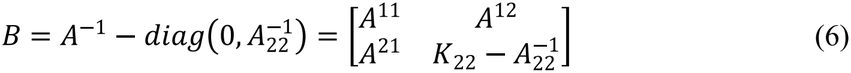

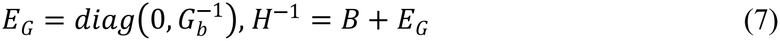

The matrix *E*_*G*_ is singular because its non-genotyped block is zero and is therefore not used as a change-of-variables matrix. The invertible transformation is defined independently from *E*_*G*_.

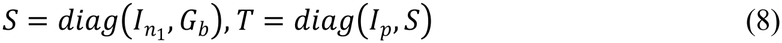

Let *x* = *(β*^*T*^, *u*_*1*_^*T*^, *u*_*2*_^*T*^)^*T*^ and set *x* = *Tγ*, where *γ* = *(β*^*T*^, *u*_*1*_^*T*^, *η*^*T*^)^*T*^ and *u*_*2*_ *= G*_*b*_*η*.

Premultiplying *C(Tγ)* = *b* by *T*^*T*^ gives the congruent IF-BLUP system:

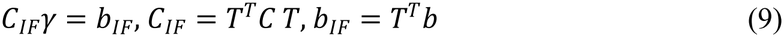

Expanding Eq. 9 produces a symmetric coefficient matrix whose genomic terms require products with *G*_*b*_ but no construction of *G*_*b*_^*−1*^:

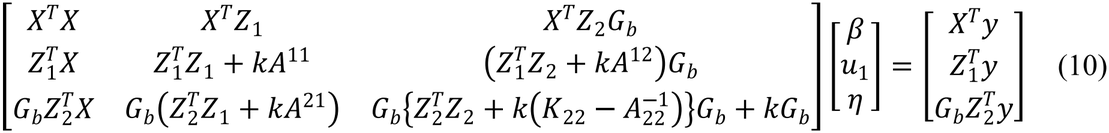

After convergence, the fixed effects and breeding values in the original animal-space parameterization are recovered by Eq. 11. This recovery map is one-to-one in the positive-definite working-matrix branch.

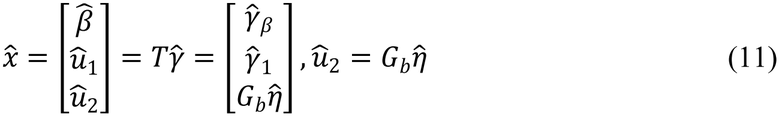

Assume A ≻0, G_b_ ≻0, and positive-definite covariance matrices Σ_a_ and Σ_e_ (and Σ_pe_ if a permanent-environment effect is included). After a stated reference-level or linear constraint, the fixed-effect design must have full column rank on the solved space, and every random-effect precision block must be well defined. Under these conditions T is nonsingular. For every non-zero vector v, v^T^C_IF_v = (Tv)^T^C(Tv) > 0 on the estimable parameter space; thus, the congruent system preserves symmetry and positive definiteness. Here, algebraically exact means that, for the same working G_b_, pedigree, design matrices, covariance parameters and constraints, the transformation introduces no low-rank, sparse or marker-space approximation to the target animal-space equations. Finite-precision agreement still depends on numerical arithmetic and the PCG stopping tolerance, and cross-software comparisons are therefore described as numerical concordance rather than proof of this identity.

Zero-ridge low-rank case. The raw marker-derived operator K_g_ = MM^T^ is positive semidefinite and may be rank deficient when the number of genotyped animals exceeds the effective marker rank. In this case the transformation is rank deficient, so the nonsingular-congruence, SPD and exact-equivalence theorem does not apply. A separate formulation based on a pseudoinverse or an explicitly range-restricted model would be required to analyse that branch.

#### 2.1.3 Multi-trait extension

For the multi-trait model, let U ∈ ℝ^nxt^ contain animal breeding values in its trait columns and use trait-major (Fortran-order) stacking: u = vec_F_(U) = (u_1_^T^, …, u_t_^T^)^T^. Let Σ_a_ and Σ_e_ denote the additive-genetic and residual covariance matrices among traits, respectively.

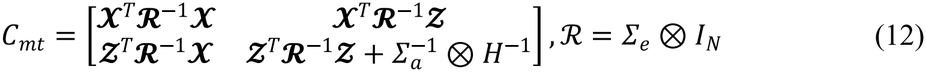

Under this stacking convention, the animal-space transformation is applied separately to each trait, while the fixed-effect block is left unchanged:

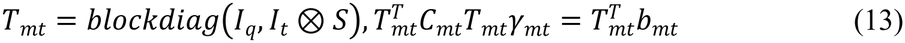

This congruence eliminates explicit occurrences of G_b_^−1^ and preserves the trait-major covariance structure. The displayed residual form assumes complete trait blocks. For a residual unit with observed-trait subset O, the correct weight is (Σ_e_[O,O])^−1^; it is generally not equal to (Σ_e_^−1^)[O,O]. Repeated records additionally require a stable residual-unit key that distinguishes measurement occasions rather than mapping observations only by animal identifier.

### 2.2 Implementation

#### 2.2.1 Implicit G operations

Direct construction and storage of the dense *n* × *n* matrix *G* incurs *O(n*^*2*^) memory cost. Following the VanRaden (2008) definition(*24*), we use the centered and scaled marker matrix *M*, such that:

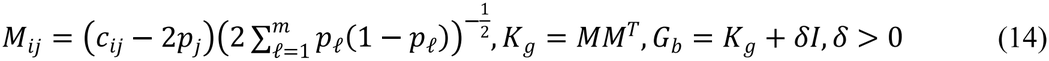

where c_ij_ is the hard-call genotype and p_j_ is the allele frequency at marker j. The common normalising denominator in Eq. 14 defines the unweighted VanRaden kernel. For the positive-definite working-matrix branch, δ > 0. Within the PCG iteration, the required matrix-vector product is never computed by explicitly forming a dense genomic matrix. Instead, for any vector v:

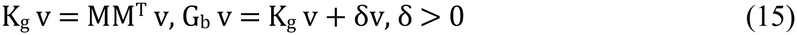

This computational path first projects v into marker space via M^T^v (complexity O(nm)), then back into individual space via M(·) (complexity O(nm)), avoiding the O(n^2^) storage and operation cost of an explicit genomic matrix. When the positive-definite theorem is invoked, the applied working operator must include an actual positive-definiteness-preserving term, for example G_b_v = M(M^T^v) + δ v with δ > 0, or another validated full-rank blend, without forming a dense matrix. The marker matrix M is further stored in int2 representation, as described below, to reduce the raw genotype payload.

#### 2.2.2 Sparse handling of A_22_^−1^

The MME of ssGBLUP also requires the term 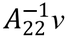, where A_22_ is the dense sub-block of *A* corresponding to genotyped individuals. Direct inversion of *A*_*22*_ scales as *O(n*^*3*^). Partitioning the sparse inverse pedigree relationship matrix *A*^*−1*^ by non-genotyped (subscript 1) and genotyped (subscript 2) groups(*45*):

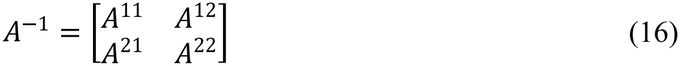

the Schur complement (Banachiewicz inversion formula) gives:

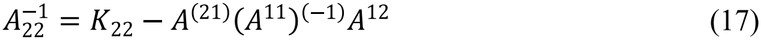

The product A_22_^−1^v is computed through the following sparse operations: (1) sparse projection x_1_ = A^12^v; (2) sparse linear solve A^11^w = x_1_ using the pre-computed sparse Cholesky factor L_11_ of A^11^; (3) sparse back-substitution x_2_ = A^21^w; (4) linear combination A_22_^−1^v = K_22_V − x_2_. This is an operator for A_22_^−1^v only. If the effective genomic working matrix includes a blend with A_22_, the separate product A_22_v is also required and must not be replaced by the inverse operator or silently omitted.

#### 2.2.3 Int2 marker-matrix storage

To reduce marker-matrix memory, hard-called biallelic genotypes are stored in a lossless 2-bit representation(*46*): 00, 01 and 10 encode the three genotype classes and 11 denotes a missing raw call. Four calls are packed into one uint8 byte, giving a 32-fold reduction in the raw genotype payload relative to float64 storage. This lossless statement concerns storage of the original hard calls only. If a missing call is assigned the corresponding mean-centred value during matrix-vector arithmetic, that operation is mean imputation and is distinct from the 2-bit encoding. Allele frequencies and scaling terms are retained separately in floating-point form and applied during matrix-vector products. Numba-JIT kernels operate on the packed calls without materializing a full floating-point marker matrix. The 32-fold figure refers only to the genotype payload; end-to-end peak-memory savings are smaller and depend on indices, scaling vectors, work arrays and solver state.

#### 2.2.4 PCG preconditioning

We implemented complementary preconditioning strategies for the tested genomic architectures and evaluated their effects on convergence. Their benefit is configuration- and spectrum-dependent; neither strategy guarantees rapid convergence or numerical stability for every million-scale problem. Both are used only as preconditioners and do not alter the target coefficient system.

##### Woodbury-LMP preconditioner

For populations whose genomic relationship structure is well approximated by a diagonal-plus-low-rank form, let P_LMP_ = D_p_ + VV^T^, where D_p_ is positive definite and V ∈ℝ^nxr^ has rank r ≪n. The Woodbury matrix identity gives:

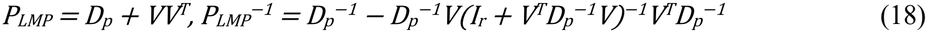

which reduces preconditioner application to operations on the small r × r system (I_r_ + V^T^D_p_^−1^V).

##### APY-like preconditioner

For populations with a clear core/non-core structure, we partition genotyped individuals into a core group (size *N*_*c*_) and a non-core group (size *N*_*n*_). The APY approximation gives:

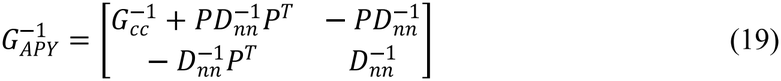

Where:

- 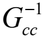is the direct inverse of the core block.
- *G*_*nc*_ represents the relationship between non-core and core individuals.
- 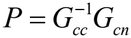(Note: in implementation, we use 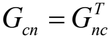).
- *D*_*nn*_ is a diagonal matrix representing the conditional variance of non-core individuals given the core.

The preconditioner is applied implicitly to avoid dense matrix storage.

### 2.3 Datasets

#### 2.3.1 Simulated datasets

All simulated datasets were generated using the Simer software package with its preset livestock species template and standard breeding parameters. Quantitative trait nucleotides (QTNs) were simulated under an additive genetic architecture, with 100 QTNs used to generate genetic values. Unless otherwise specified, three correlated traits were simulated with heritability values of 0.5, 0.4 and 0.3, respectively, to test multi-trait models. Four categories of simulations were used in the revised experimental design: (1) for equivalence validation, a dataset comprising 100,000 pedigree records, 30,000 phenotypic records, and 10,000 genotyped individuals; (2) for the cross-software benchmark, population scales of 10,000, 20,000, and 30,000 genotyped individuals with 50,000 SNPs and three traits, embedded within a 100,000-individual pedigree to support both GBLUP and ssGBLUP testing; (3) for convergence-behavior interpretation, controlled GBLUP and ssGBLUP datasets varying c = m/n_geno_, absolute genotyped scale, three-generation pedigree coupling, phenotype coverage and preconditioning; and (4) for large-workload evaluation, three simulated stress-test structures representing human-cohort-scale GBLUP, dairy-evaluation-scale ssGBLUP and China national-pig-system-scale ssGBLUP. The China-scale scenario used 2,346,123 pedigree animals, 773,528 complete two-trait phenotype units, 75,532 genotyped animals and 43,832 SNPs (c = 0.580); published National Animal Husbandry Service aggregate statistics served solely as scale anchors. Its purpose was to add a China-relevant, pedigree-coupled workload between the marker-dense human-cohort and extreme low-c dairy designs, not to reproduce a national evaluation dataset. In addition to these controlled convergence experiments, a fixed-marker single-trait GBLUP scaling check was performed by holding the SNP number at 50,000 and increasing the number of genotyped animals from 20,000 to 1,280,000. This experiment was used only as an engineering boundary check for genomic-only expansion and is reported in Supplementary Table 12.

#### 2.3.2 Sichuan evaluation dataset

Real-world application of IF-BLUP used the Sichuan provincial joint genetic-evaluation data set, which maintains 1.25 million phenotypic–pedigree records for pigs from seven breed groups — the commercial breeds Duroc, Landrace and Yorkshire together with Sichuan indigenous genetic resources (Chenghua, Neijiang, Yanan and Tibetan) — collected from 42 core national and provincial breeding farms over a 15-year span (2011–2025). Genotypes were available for 84,625 individuals typed on a 50K SNP panel (PorcineSNP50 BeadChip). After quality control (call rate > 0.95 per individual, MAF > 0.01, HWE P > 1 × 10^−6^) 84,625 genotyped individuals and 41,285 SNPs were retained. Phenotypic records covered three economically important traits: days to 100 kg (D100), backfat thickness (BF) and total number of piglets born (TNB). All records were generated in the course of routine breeding and performance testing; no animal was handled or sampled for the purpose of this study, which therefore required no separate animal-experimentation approval. Data collection, storage and use were governed by the Institutional Animal Care and Use Ethics Protocol of Sichuan Agricultural University (SAU-2023-084).

One three-trait animal-space ssGBLUP analysis was fitted to the assembled data set. Fixed effects were herd–year–season contemporary group, sex and parity, together with a linear covariate on age or off-test weight for the growth and carcass traits. Additive genetic values were the only random effect in addition to the residual, and the genetic (co)variance matrix was the 3 × 3 matrix of additive-genetic (co)variances among D100, BF and TNB. D100 and BF contribute a single record per animal, whereas TNB contributes one record per parity. A residual unit is therefore the animal for the growth and carcass traits and the animal–parity combination for TNB. Residual covariance was specified among traits within a residual unit, and residuals from distinct residual units were assumed independent; no permanent-environment effect was fitted. This is the residual structure assumed by the trait-major Kronecker form in Supplementary Method M3, and it is the only repeated-record structure used for the reported analyses.

Two genomic-operator configurations were used and are distinguished explicitly throughout. The implicit (IF-BLUP) analyses used the marker-derived genomic working operator that appears in the transformed system, Gb v = M[D(M^T^v)] + δ v with δ > 0, evaluated as a sequence of matrix–vector products without forming a dense genomic matrix or its inverse. The cross-software ssGBLUP comparisons additionally used the explicit blended relationship matrix Gb = 0.95G + 0.05A22, as listed for each package in Supplementary Table 1. These configurations belong to the same ssGBLUP model class but use different genomic covariance operators.

Two features of this setting define the analysis. Records from multiple owners, management systems and time periods are combined in one centralized evaluation under uneven genotype coverage, and the enterprise-specific containment of the contributing records means that a single joint analysis replaces the alternative of running separate per-enterprise evaluations and integrating their results afterwards.

### 2.4 Benchmark protocol

We evaluated IF-BLUP across a dual-socket Intel Xeon Gold 6526Y server with 2 TB DDR5 RAM, NVIDIA CUDA-compatible GPUs used for cross-platform checks, and a Hygon DeepCalc No. 3 BW1000 accelerator with 64 GB high-bandwidth memory. IF-BLUP used Python 3.12 and Numba-JIT. Comparisons used BLUPF90+ v2.72 with RENUMF90 and HIBLUP v1.6.0. IF-BLUP PCG stages used a relative residual tolerance of 1 × 10^−6^, and corresponding stopping thresholds were matched in the other packages where supported. Matched comparisons used identical input datasets and parallel CPU execution. Wall time was measured from process invocation to convergence and peak memory as maximum resident set size. Unless otherwise stated, the reported engineering measurements are single runs rather than replicated timing experiments.

### 2.5 Numerical concordance testing

Numerical concordance testing. We compared IF-BLUP with BLUPF90 and HIBLUP(*31, 47*) using the simulated dataset containing 10,000 genotyped animals within a pedigree of 100,000 animals. Each program produced ABLUP and ssGBLUP breeding-value estimates. Pairwise scatter plots, Pearson correlations, root-mean-square differences, regression slopes and intercepts were evaluated for the full population and for genotyped and non-genotyped subsets. These analyses test implementation-level concordance and the qualitative redistribution of predictions after genomic information is introduced across packages with different matrix conventions.

## 3. Results

We separate forms of evidence that address different questions. The Sichuan analysis uses a provincial joint-evaluation data set as an application-scale context; common-data analyses assess implementation-level concordance across software; controlled benchmarks identify the model classes in which the formulation is advantageous; an implementation-level timing comparison on an independent Duroc working model isolates the contribution of the marker-operator kernels within a single codebase; and convergence experiments and simulations examine the practical operating regime.

### 3.1 Application-scale analysis of a provincial joint-evaluation dataset

The application-scale setting uses phenotype, pedigree and genotype records assembled within the Sichuan provincial joint genetic-evaluation system. Participating breeding enterprises contributed records to the centralized system. In the 2024 performance-testing cycle, the participating core breeding farms included 14 external-breed and five local-pig farms. The intended analysis is a unified full-pedigree multi-trait animal-space evaluation, rather than separate analyses divided by enterprise, pedigree depth, trait or computing device. The assembled source data span 15 years and 42 breeding farms, comprising 1.25 million phenotypic–pedigree records and 84,625 genotyped pigs. For the common-data cross-software comparison, we used a three-generation traced pedigree of 283,412 animals with the three traits D100, BF and TNB on matched input data (Methods; Supplementary Table 13).

On the assembled source data, IF-BLUP completed the intended three-trait full-pedigree ssGBLUP analysis in 109 min with 316.31 GB peak memory, on a single dual-socket Intel Xeon Gold 6526Y server with 2 TB of DDR5 memory (Methods).

### 3.2 Common-data comparisons assessed implementation-level concordance

For a common-data comparison, we constructed a pedigree-traced subset and compared the three programs on matched input data (Supplementary Table 13). Agreement was very high between IF-BLUP and HIBLUP for all three traits (Pearson r = 0.99964–0.99975) and consistently lower, though still strong, against BLUPF90 (r = 0.97787–0.98100; Supplementary Table 15); the residual BLUPF90 differences may reflect differences in genomic-matrix construction, blending, allele-frequency scaling and convergence criteria rather than solver drift. Under the shared three-generation traced pedigree, IF-BLUP completed the analysis in 8.00 min with 15.10 GB peak memory, compared with 44.62 min and 601.00 GB for HIBLUP and 58.17 min and 82.00 GB for BLUPF90 (Supplementary Tables 14 and 16).

### 3.3 Numerical comparisons assessed implementation-level concordance

We assessed implementation-level agreement on a simulated dataset containing pedigree, phenotype and genotype records. IF-BLUP, BLUPF90 and HIBLUP were each considered for ABLUP and ssGBLUP, allowing comparisons across the full population and within genotyped and non-genotyped subsets.

The numerical comparisons address implementation-level concordance and the qualitative redistribution of predictions after genomic information is introduced. Across programs, ssGBLUP estimates agreed closely, and the shift from ABLUP to ssGBLUP was of similar magnitude and direction in each package (Fig. 3).

**Fig. 1.**
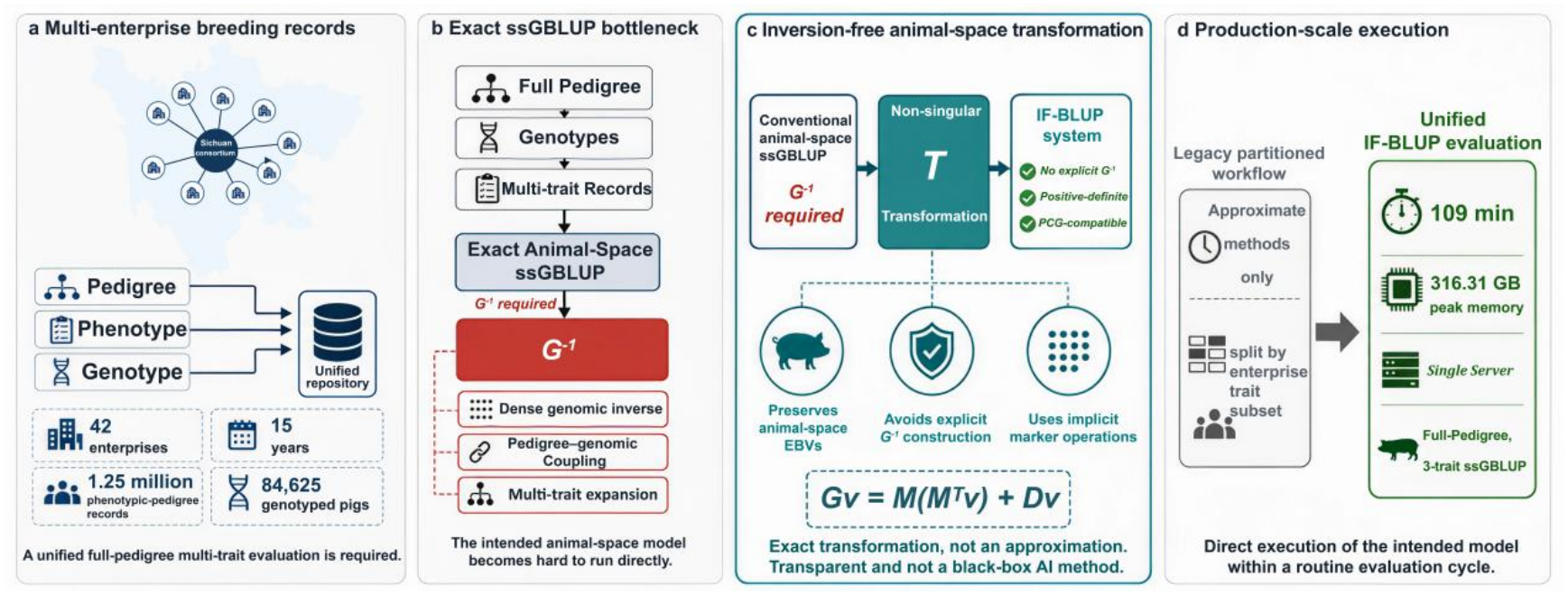
From multi-enterprise breeding records to inversion-free animal-space ssGBLUP. a, Pedigree, phenotype and genotype records from multiple breeding enterprises are integrated into a unified repository for full-pedigree, multi-trait evaluation. b, Conventional exact animal-space ssGBLUP requires dense G^−1^ operations, creating computational bottlenecks through pedigree–genomic coupling and multi-trait expansion. c, IF-BLUP applies a non-singular congruence transformation that avoids explicit G^−1^ construction while preserving the animal-space target under the stated conditions and enabling PCG-compatible implicit genomic operations. d, Legacy evaluations at production scale rely on approximate methods applied within enterprise- and trait-specific subsets, whereas the transformed formulation enables unified full-pedigree, three-trait ssGBLUP on a single server and completes the analysis in 109 min with 316.31 GB peak memory.

**Fig. 2.**
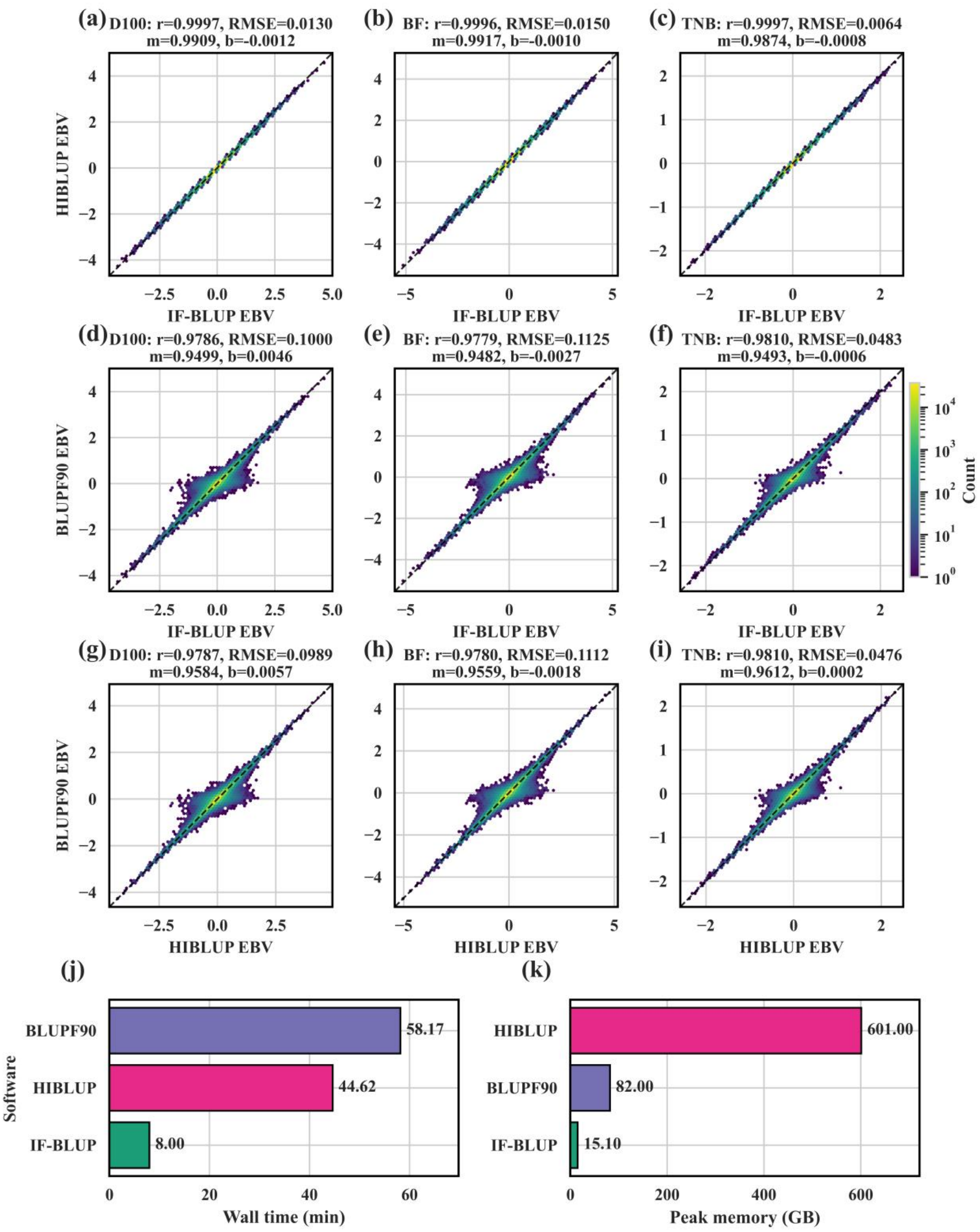
Cross-software concordance and resource use on a common Sichuan subset. a–i, Pairwise comparisons of estimated breeding values from IF-BLUP, HIBLUP and BLUPF90 for D100, BF and TNB in a pedigree-traced subset. Dashed lines denote y = x; correlation, RMSE, regression slope and intercept are shown only as implementation-level diagnostics. j,k, Wall time and peak memory for the common three-trait analysis. These panels assess implementation-level concordance and computational performance on matched input data. Panels a–i use the 283,412 common predicted individuals of the traced subset; panels j,k report the matched three-trait subset analysis and its recorded resource use.

**Fig. 3.**
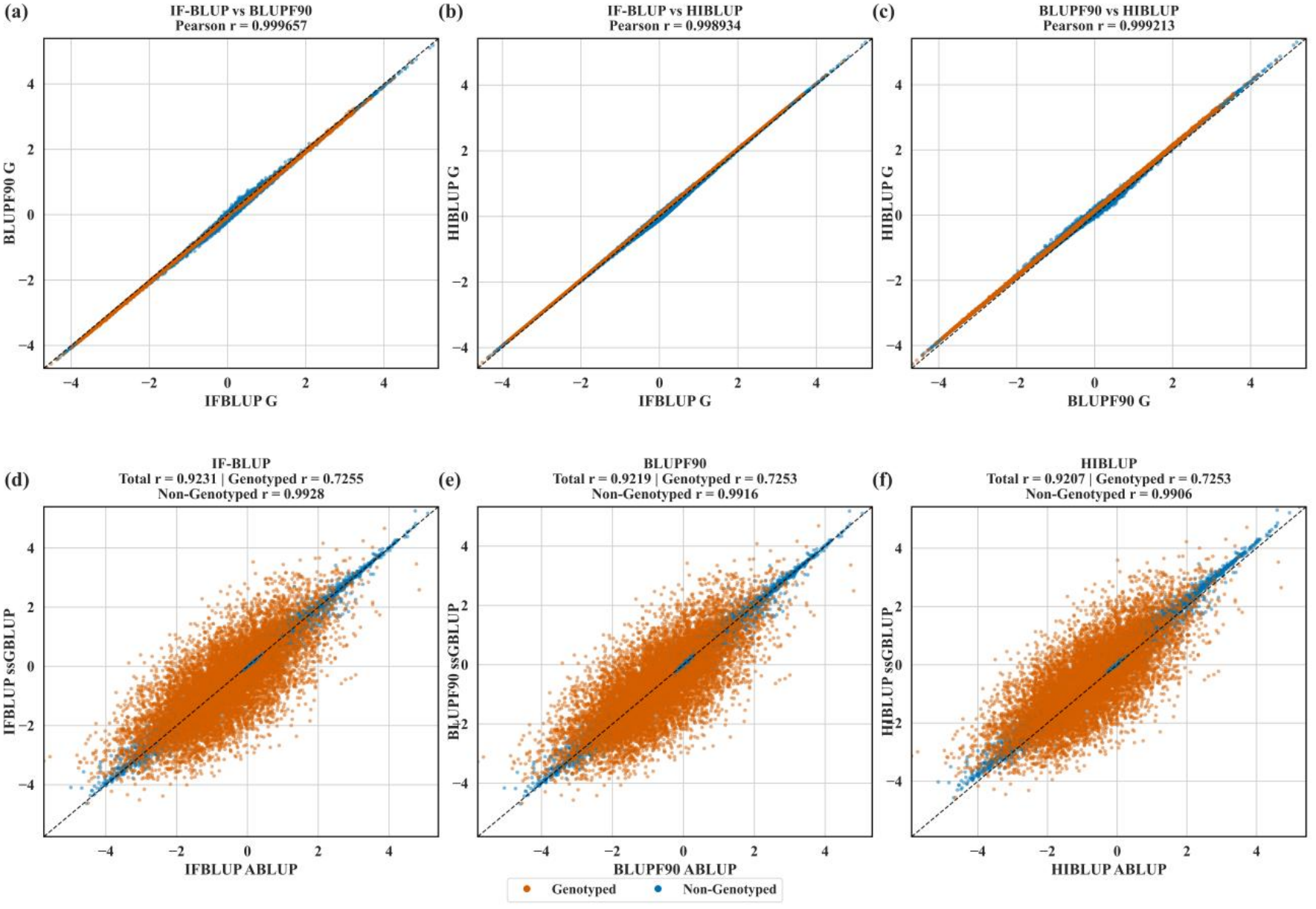
Numerical concordance and genomic-information redistribution. a, Pairwise comparisons of ssGBLUP breeding-value estimates from IF-BLUP, BLUPF90 and HIBLUP. b, Comparisons between ssGBLUP and ABLUP estimates within each program, shown for the full population and for genotyped and non-genotyped subsets. The analyses assess implementation-level concordance and qualitative redistribution of predictions after genomic information is introduced.

### 3.4 Computational performance was assessed across model classes

We mapped the performance regime across GBLUP and ssGBLUP, single-trait and multi-trait models, genotype sample sizes, and available hardware configurations (Fig. 4; Supplementary Table 3).

**Fig. 4.**
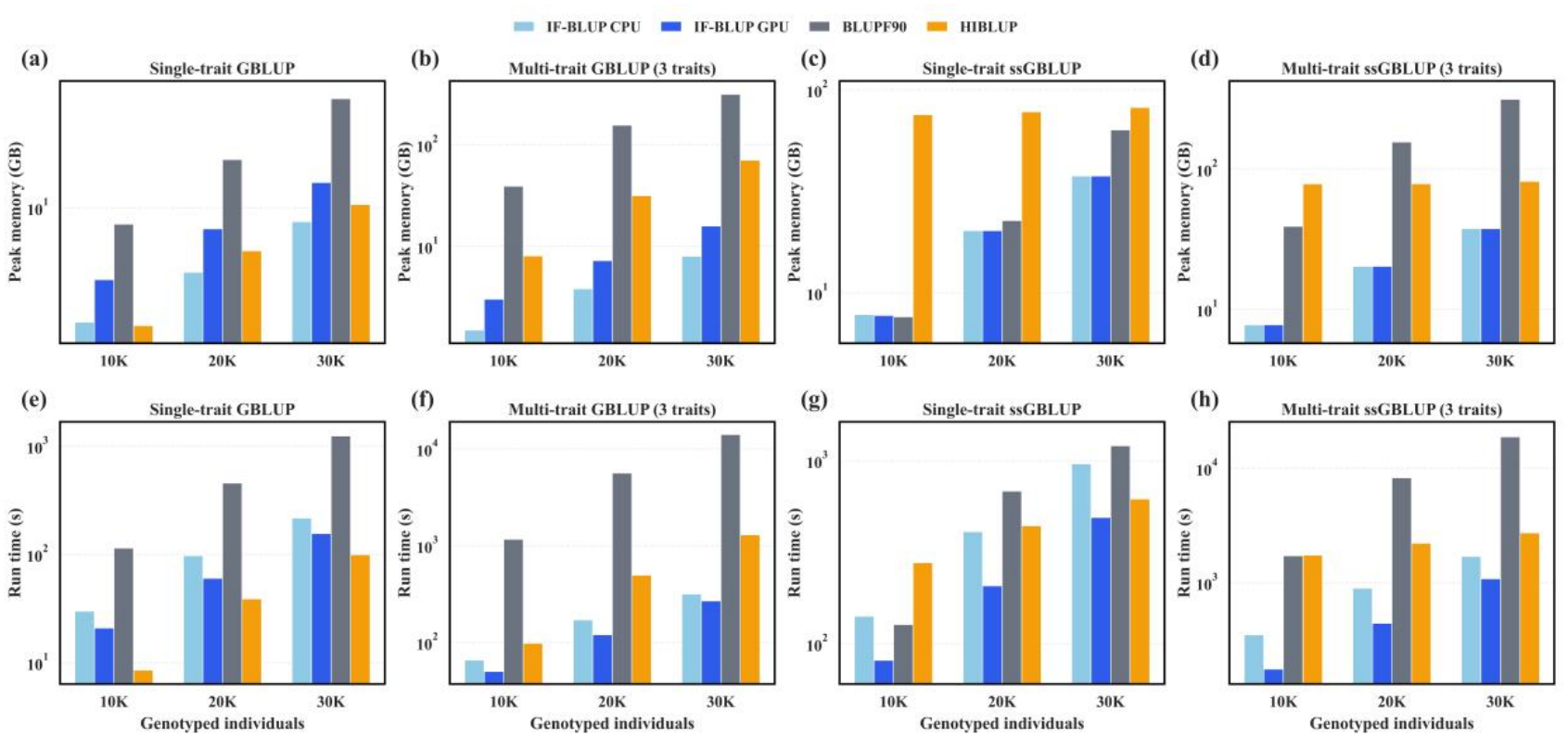
Model-dependent runtime and memory performance. Peak memory and wall time are compared for single-trait and multi-trait GBLUP and ssGBLUP across the tested genotype sample sizes.

In moderate single-trait GBLUP settings, the comparison distinguishes runtime and memory requirements among implementations. At 30,000 genotyped animals with 50,000 markers, single-trait GBLUP used 7.91 GB and 216.97 s on CPU, or 15.35 GB and 156.25 s on GPU, in IF-BLUP, compared with 63.56 GB and 1,242.97 s for BLUPF90 and 10.58 GB and 99.79 s for HIBLUP (Supplementary Table 3).

In pedigree-coupled three-trait ssGBLUP settings, benchmarking evaluates whether the transformed formulation can reduce the cost associated with dense genomic inverse operations while retaining the intended animal-space target. At the same scale, the three-trait ssGBLUP analysis used 37.69 GB and 1,700.32 s on CPU, or 37.69 GB and 1,085.25 s on GPU, in IF-BLUP, compared with 315.60 GB and 18,803.15 s for BLUPF90 and 82.00 GB and 2,732.25 s for HIBLUP (Supplementary Table 3).

The advantage is therefore model- and configuration-dependent, and follows the computational structure of the target analysis rather than the number of genotyped animals alone.

### 3.5 Conditioning shapes the practical operating regime

Removing the genomic inverse does not remove the work; it moves that work into the iterative solver, where inversion-free formulations have historically lost their advantage through iteration growth with scale and conditioning. The transformation is therefore useful in practice only if the iteration count does not grow with the size of the system. Across the configurations tested here, spanning c = 0.1 to 20 (Fig. 5), it does not. In the fixed-size scan at 20,000 genotyped animals with the diagonal preconditioner, the reported total iteration count is 87 at c = 0.5 and falls to 70, 27 and 18 at c = 2, 5 and 10, with a single localized maximum of 2,886 iterations at c = 1.0 (Supplementary Table 4). At c = 10 the count was 18 at 5,000, 10,000 and 20,000 genotyped animals (Supplementary Table 5). The genomic-only GBLUP configuration ranges from 24 to 336 iterations with its maximum also at c = 1.0, whereas the pedigree-coupled ssGBLUP configuration stays between 109 and 130, and between 130 and 140 when phenotypes extend to all pedigree animals (Supplementary Tables 7 and 10). The pattern extends to the largest scales simulated here: in the three stress-test workloads described below, which reach 1.6 million genotyped animals, the reported iteration counts were 356, 2,090 and 2,211 (Supplementary Table 11). Data volume alone therefore did not inflate the iteration count.

**Fig. 5.**
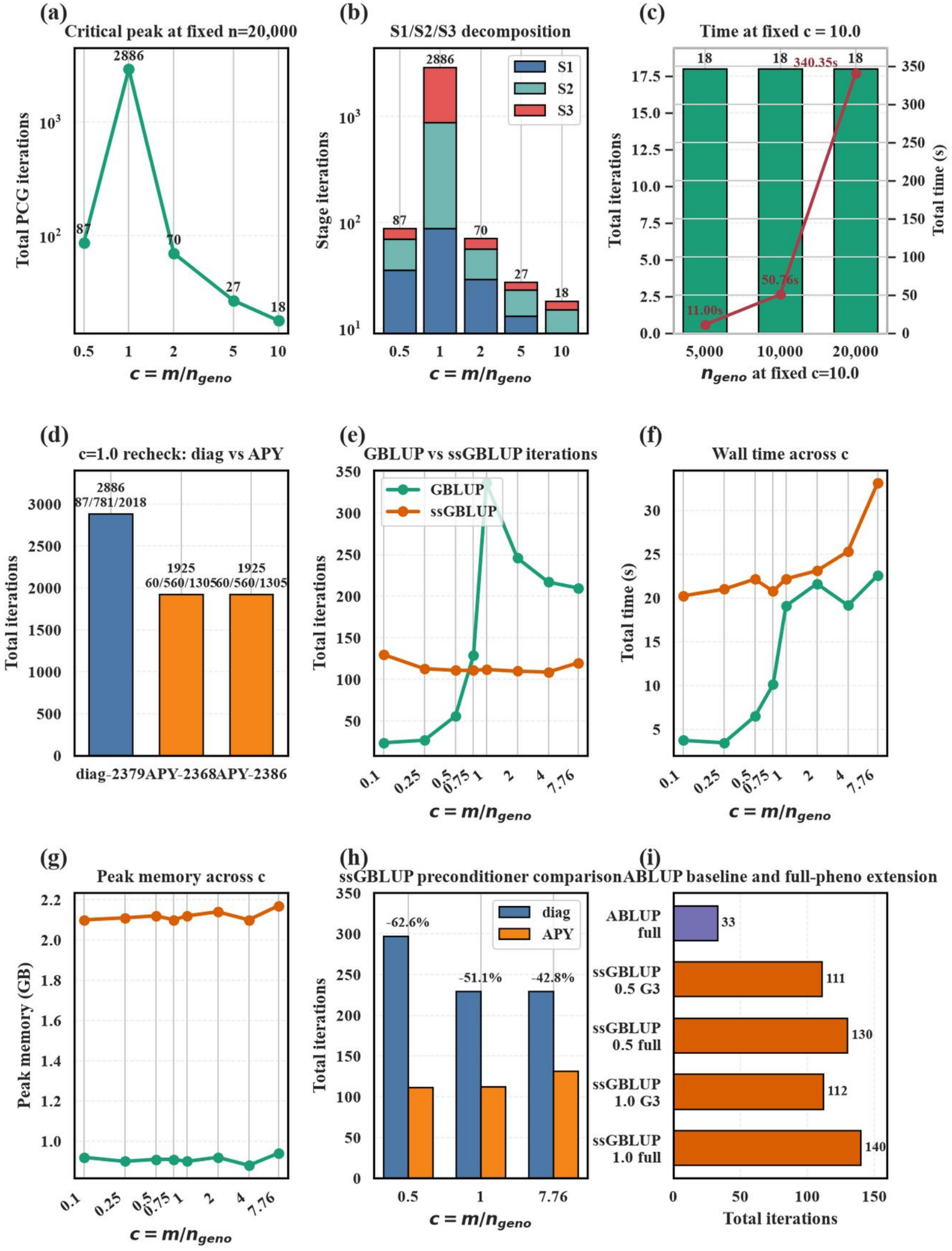
Convergence patterns across marker-to-animal ratios, pedigree structures and preconditioners. c = m/n_geno_; S1–S3 denote the three PCG stages; diag and APY denote recorded preconditioner configurations; G3 denotes G3-only phenotypes and full denotes all-animal phenotypes. Panels compare conditioning patterns across the tested designs. The underlying runs are listed in Supplementary Tables 4–10.

Preconditioning reduces the remaining iteration burden. An APY-like preconditioner lowers the total count at every representative ratio tested, from 297 to 111 at c = 0.5, 229 to 112 at c = 1.0 and 229 to 131 at c = 7.76, reductions of 63%, 51% and 43% (Supplementary Table 8). At the critical ratio c = 1.0 the third PCG stage alone carries 2,018 of the 2,886 diagonal-configuration iterations; the APY-like preconditioner lowers the total to 1,925 iterations and that stage to 1,305, and the faster of the two recorded APY runs shortens solver time to 617 s against 922 s (Supplementary Table 6). Marker-to-animal ratio, pedigree structure, the effective genomic operator and preconditioner quality therefore jointly determine the iteration burden and, with it, the runtime regime in Fig. 4, and the lower cost per matrix-vector product of the implicit formulation is not offset by additional iterations.

### 3.6 Large simulations define engineering test designs

We evaluated three large simulated workloads as engineering stress tests (Supplementary Table 11). The designs represent complementary computational structures: marker-dense GBLUP at human-cohort scale, pedigree-coupled ssGBLUP at dairy-cattle scale, and a China national-pig-system-scale ssGBLUP that uses public National Animal Husbandry Service aggregates as a livestock-system scale anchor, not individual-level data. The marker-dense human-cohort-scale GBLUP workload comprised 500,000 phenotyped and genotyped individuals and 1,000,000 SNPs (c = 2.0); it completed in 72.02 h with 149.87 GB peak memory and 356 PCG iterations. The dairy-cattle-scale ssGBLUP workload comprised 2.3 million simulated pedigree and phenotype records, 1.6 million genotyped individuals and 60,000 SNPs (c = 0.0375); it completed in 28.45 h with 510.62 GB peak memory and 2,090 PCG iterations.

The China national-pig-system-scale ssGBLUP workload used simulated data parameterized from publicly reported National Animal Husbandry Service aggregate counts: 2,346,123 pedigree animals, 773,528 complete two-trait phenotype units, 75,532 genotyped animals and 43,832 SNPs (c = 0.580). IF-BLUP completed this workload in 2 h 27 min 8 s with 326.0 GB peak memory and 2,211 PCG iterations. Together, the three stress tests characterize computational reach under their recorded configurations. At this scale, the cost per iteration matters as much as the iteration count: with the model, precision and thread count held fixed, a fused lookup-table kernel cut complete solve time by a paired median of 60.49% relative to the per-right-hand-side path of the same codebase (Supplementary Fig. 3).

## 4. Discussion and conclusion

IF-BLUP addresses a specific operational regime: full-pedigree, multi-trait animal-space ssGBLUP across a multi-owner breeding setting. Data assembled within Sichuan’s provincial joint genetic-evaluation system provide an application-scale context for this regime. The practical aim is to assess whether the intended model can be executed within a recurrent evaluation process without first dividing it into enterprise-, trait- or device-specific components. The remaining question is therefore not whether the intended model can be stated, but whether it can be re-run on schedule as records and genotypes accumulate. The relevance of the Sichuan case lies less in its provincial label than in its operating structure: centrally assembled records from multiple owners, years and traits under uneven genotype coverage.

The methodological contribution is conditional but precise. For a positive-definite genomic working matrix and an identifiable mixed model, the IF-BLUP congruence transformation is nonsingular and retains symmetry and positive definiteness while avoiding explicit genomic inverse construction. This theorem applies to the positive-definite working-matrix branch; an unregularized low-rank marker operator is a separate semidefinite formulation. Algebraic preservation follows from the stated conditions and the transformation itself.

IF-BLUP complements rather than replaces existing scalable routes. APY methods reduce animal-space cost through approximate genomic inverse structures; ssSNPBLUP obtains efficiency through marker-space parameterization; and established packages provide mature implementations of conventional mixed-model equations. IF-BLUP retains an animal-space target while moving genomic inverse work into matrix-vector operations compatible with PCG. Low-rank genomic structure can also be used as a preconditioner, so approximation and transformation need not be competing choices.

The performance comparison asks where this trade-off is favourable. IF-BLUP should be assessed against the computational structure of the target analysis, including pedigree coupling, multi-trait covariance expansion and the effective genomic operator. Avoiding inverse construction does not eliminate computational difficulty; it changes its form. For a positive-definite working matrix, standard PCG applies; for an unregularized low-rank marker operator, any compatible CG-type interpretation is limited to its effective range. Matrix-vector cost, marker-to-animal ratio, pedigree structure and preconditioner quality then determine the iteration burden and scalability.

Several limitations define the present scope. First, the algebraic result requires a nonsingular transformation, including a positive-definite genomic working matrix. The raw marker operator K_g_ = MM^T^ can be rank deficient; if the applied operator contains no positive-definiteness-preserving ridge or validated full-rank blend, T is rank deficient and the SPD/exact-equivalence theorem does not apply. Second, the multi-trait implementation covers the observation and repeated-record structures validated here, including TNB records repeated across parities, which were modelled with an animal-by-parity residual-unit key; arbitrary missing-trait patterns with correlated residuals would require pattern-specific handling. Third, fixed-marker genomic problems can incur high iteration counts and will need stronger adaptive preconditioning. Fourth, metafounders, genetic groups and other structured base populations require additional transformed blocks and validation. Finally, the largest workloads are simulated engineering tests and do not demonstrate predictive validity or performance in external populations.

Future work should focus on adaptive preconditioning, positive-definite implicit genomic representations, broader base-population structures and repeated workloads such as variance-component estimation. The derivation establishes that a congruence-transformed animal-space formulation preserves the intended model while avoiding explicit construction of a dense genomic inverse. Whether a target evaluation becomes operationally routine then depends on data volume, model class and available memory — precisely the regime IF-BLUP addresses.

## Supporting information

Supplementary Methods, Results, Figures 1-3 and Tables 1-16

## Author contributions

X. Yang and S. Wang contributed equally to this work. Together they conceived and designed the study and developed the method, with X. Yang leading the software implementation, formal analysis and writing of the original draft, and S. Wang contributing to software development, formal analysis, visualization and writing of the original draft. Y. Xian carried out the investigation and curated the data. L. Zhu (Liangyu) contributed to conceptualization, methodology, investigation and visualization. S. Chen contributed to the investigation and data curation. Y. Yang carried out the investigation and provided resources. Y. Liu provided resources and contributed to data curation. Y. Zhao contributed to methodology and formal analysis. Y. Wang performed the investigation and curated the data. X. Zhou contributed to validation and provided resources. X. Li contributed to conceptualization and supervision. X. Qiu provided resources and contributed to data curation. M. Gan contributed to validation, investigation and resources. L. Zhu (Li) conceived and supervised the study, acquired funding and administered the project. L. Shen conceived and supervised the study, administered the project and revised the manuscript. All authors discussed the results, commented on the manuscript and approved the final version.

## Data availability

All data supporting the findings of this study are presented in the paper and its Supplementary materials. The simulated data sets and the simulation parameter files are available at https://github.com/WangSonglin992/Inversion-Free-BLUP; the derived summary tables are provided as Supplementary data. The Sichuan joint-evaluation data set consists of phenotype, pedigree and genotype records contributed by the participating breeding enterprises and core breeding farms, and is governed by data-use agreements between the contributing enterprises and farms and Sichuan Agricultural University; the individual-level records are proprietary and cannot be distributed publicly. Requests for access to the Sichuan data should be addressed to the corresponding author, who will forward them to the contributing enterprises and farms. A request must state the intended analysis, the individuals seeking access, the variables requested, the retention period and the arrangements for secure storage and deletion of the transferred records; approved requests are granted a written controlled-access agreement limited to the approved analysis and are subject to acknowledgement of the contributing enterprises and farms in any resulting publication. The Duroc genotypes and phenotypes used for the implementation benchmark are proprietary and are available from the corresponding author under the same controlled-access conditions.

Editors and reviewers can be given access to the aggregated, non-identifying data underlying each reported figure and table through the corresponding author under the same controlled-access conditions.

## Code availability

An IF-BLUP software distribution, example parameter cards and runtime instructions are available at https://github.com/WangSonglin992/Inversion-Free-BLUP. The public distribution contains precompiled computational modules.

## Acknowledgements

This work was supported by National Natural Science Foundation of China (32421005); China Agriculture Research System of MOF and MARA (CARS-34); Sichuan Science and Technology Program (2026NXYZ0009); Pig Industry Technology System Innovation Team of Sichuan Province (SCCXTD-2027-08-09); Double Branch Plan of Sichuan Agricultural University. The funders had no role in study design, data collection and analysis, decision to publish, or preparation of the manuscript.

