## Supplementary Methods, Results, Figures 1-3 and Tables 1-16 for "A congruence transformation enables scalable animal-space genomic evaluation"

#### Contents


Supplementary Methods
Supplementary Results
Supplementary Figures
Supplementary Tables


#### Supplementary Methods

##### M1. Canonical univariate formulation and scope

This section expands the derivation in the main text and uses the same notation. Let $y = X\beta + Zu + e$, with breeding values partitioned as $u = (u_1^T, u_2^T)^T$ for non-genotyped and genotyped animals. Let $Z = [Z_1\ Z_2]$, $k$ be the variance ratio, and let $G_b$ denote the genomic working matrix actually used in the equations.

$$H^{-1} = A^{-1} + \begin{bmatrix} 0 & 0 \\ 0 & {G_b}^{-1} - A_{22}^{-1} \end{bmatrix} \tag{S1}$$

Define $B = A^{-1} - \mathrm{diag}(0, A_{22}^{-1})$, so that $H^{-1} = B + E_G$ with $E_G = \mathrm{diag}(0, G_b^{-1})$. The singularity of $E_G$ is not a defect: $E_G$ is a precision contribution and is not used as a change-of-variables matrix.

$$B = A^{-1} - diag\left(0, A_{22}^{-1}\right) = \begin{bmatrix} A^{11} & A^{12} \\ A^{21} & K_{22} - A_{22}^{-1} \end{bmatrix}$$

$$S = diag\left(I_{n_1}, G_b\right), T = diag\left(I_p, S\right) \tag{S2}$$

Set $x = T\gamma$, where $\gamma = (\beta^T, u_1^T, \eta^T)^T$ and $u_2 = G_b\eta$. Premultiplication of the conventional system $Cx = b$ by $T^T$ gives the same-system congruence:

$$C_{IF}\gamma = b_{IF}, C_{IF} = T^T C\, T, b_{IF} = T^T b \tag{S3}$$

The relevant genotyped diagonal block in the expanded system is $G_b[Z_2^T Z_2 + k(A^{22} - A_{22}^{-1})]G_b + kG_b$. The remaining blocks are $X^T Z_2 G_b$, $(Z_1^T Z_2 + kA^{12})G_b$ and their transposes. Thus the transformed system requires products with $G_b$ but no construction of $G_b^{-1}$. In particular, the final term is $+kG_b$; a term $+kI$ would be incorrect in this parameterization.

$$\hat{x} = \begin{bmatrix} \hat{\beta} \\ \hat{u}_1 \\ \hat{u}_2 \end{bmatrix} = T\hat{\gamma} = \begin{bmatrix} \hat{\gamma}_\beta \\ \hat{\gamma}_1 \\ G_b\hat{\eta} \end{bmatrix}, \hat{u}_2 = G_b\hat{\eta} \tag{S4}$$

The recovery in (S4) is part of the algorithm, including the implicit and multi-trait paths. It is the recovered animal-space breeding value $\hat{u}_2$, not the auxiliary coordinate $\eta$, that is interpreted.

The exact congruence result is conditional. If $G_b$ is symmetric positive definite, the variance matrices are positive definite and the fixed effects are identifiable or appropriately constrained, then $T$ is nonsingular and $v^T C_{IF}\, v = (Tv)^T C(Tv) > 0$ on the estimable parameter space. The system is then symmetric positive definite and standard PCG theory applies.

#### M2. Raw low-rank implicit operator versus positive-definite working matrix

The marker-derived kernel $G_0 = MDM^T$ is positive semidefinite. Its rank is at most rank(M), so it can be rank deficient when the number of genotyped animals exceeds the effective marker rank. The fact that the product is evaluated implicitly is not the source of rank deficiency; the rank is inherited from the marker matrix.

For a positive-definite working-matrix implementation, the implicit operator must include the effective regularization or full-rank blend used by the analysis. A simple example is $G_b v = M[D(M^Tv)] + \delta v$ with $\delta > 0$. This adds only an $O(n_{gen})$ vector operation and does not require construction of a dense $G_b$.

If the raw zero-ridge operator $G_0$ is used instead, S and T are rank deficient. The transformed equations are symmetric positive semidefinite and compatible when the right-hand side lies in their range. The auxiliary coordinate $\eta$ is then not generally unique, while $u_2 = G_0\eta$ is defined on the effective range. CG/PCG-type iterations in this branch are interpreted as iterations on that effective range, provided that the right-hand side and preconditioner are compatible. This is not a nonsingular transformation or a full-space SPD-PCG theorem, nor is it a direct use of an ordinary inverse $G_0^{-1}$.

#### M3. Multi-trait extension

Let $U \in \mathbb{R}^{n \times t}$ contain animal breeding values in trait columns and use trait-major (Fortran-order) stacking: $u = vec_F(U) = (u \cdot 1^T, \ldots, u \cdot t^T)^T$. With additive-genetic covariance $\Sigma_a$ and residual covariance $\Sigma_e$, the balanced-residual-unit form is:

$$C_{mt} = \begin{bmatrix} \boldsymbol{\mathcal{X}}^T \boldsymbol{\mathcal{R}}^{-1} \boldsymbol{\mathcal{X}} & \boldsymbol{\mathcal{X}}^T \boldsymbol{\mathcal{R}}^{-1} \boldsymbol{\mathcal{Z}} \\ \boldsymbol{\mathcal{Z}}^T \boldsymbol{\mathcal{R}}^{-1} \boldsymbol{\mathcal{X}} & \boldsymbol{\mathcal{Z}}^T \boldsymbol{\mathcal{R}}^{-1} \boldsymbol{\mathcal{Z}} + \Sigma_a^{-1} \otimes H^{-1} \end{bmatrix}, \mathcal{R} = \Sigma_e \otimes I_N \tag{S5}$$

The animal-space transformation is applied separately to each trait and leaves the fixed-effect block unchanged. Under trait-major stacking, the Kronecker order is $I_t \otimes S$, not $S \otimes I_t$. A block-diagonal form is required because fixed-effect dimensions can differ by trait.

$$T_{mt} = blockdiag\left(I_q, I_t \otimes S\right), T_{mt}^T C_{mt} T_{mt} \gamma_{mt} = T_{mt}^T b_{mt} \tag{S6}$$

Equation (S5) directly applies to balanced residual units. For an observation containing only the trait subset O, the correct residual precision is $(\Sigma_e[O,O])^{-1}$, which is generally different from $(\Sigma_e^{-1})[O,O]$. Repeated records must be indexed by a residual-unit key (for example, animal, parity and measurement occasion), not by animal identifier alone.

#### M4. Matrix-vector implementation

The raw marker operation is evaluated without forming an $n_{gen} \times n_{gen}$ dense matrix: $G_0v = M[D(M^Tv)]$. It first projects v into marker space and then projects back to animal space. This saves dense-matrix storage but does not by itself alter the rank of the kernel. The full working operator used for an SPD result must be the operator actually applied in these products.

For the pedigree term, $A_{22}^{-1}v$ is obtained from the Schur complement $A^{22} - A^{21}(A^{11})^{-1}A^{12}$. The implementation therefore uses sparse projections, a sparse solve with the factor of $A^{11}$, and a sparse back-substitution; it does not construct a dense $A_{22}^{-1}$.

Hard-called biallelic genotypes are stored losslessly with two bits per call: 00, 01 and 10 encode the three genotype classes and 11 denotes missing data. Four calls fit in one uint8 byte. Relative to a float64 raw genotype payload, this is a 32-fold payload reduction; it is not a 32-fold reduction in whole-program peak memory because scaling vectors, indices, work arrays and solver state remain.

The Woodbury-LMP and APY-like preconditioners are evaluated as aids to convergence. Their benefit depends on the spectrum, configuration and population structure; neither method guarantees rapid convergence or numerical stability for every large problem.

#### M5. Numerical-concordance and reproducibility statements

Cross-software EBV comparisons assess numerical concordance on common data. They do not establish algebraic identity because software can differ in genomic-matrix construction, blending, scaling, centring, convergence rules and finite-precision arithmetic. Algebraic preservation is established by the same-matrix congruence above under its stated conditions.

Runtime and memory values are single-run engineering measurements unless repeated measurements are reported.

#### M6. Matched three-implementation benchmark on Duroc data

We used a frozen three-trait GBLUP working model for AGE100, BF100 and EMA100, with all three traits observed for each animal. The 6,467 animals came from an independent Duroc data set maintained by our group. Their genotypes were imputed to whole-genome-sequence density with Beagle 5.4, giving 121,714 markers, filtered at a per-marker missing-rate threshold of 0.1. Traits were standardized and fitted with F_Y_S and sex as fixed effects (89 columns per trait). We set the genetic working covariance to 0.5 times the covariance of the standardized phenotypes after removing fixed effects, and the residual working covariance to 0.5 times the diagonal of that covariance matrix. These fixed choices were not REML estimates. All working covariance matrices were positive definite without repair (Cholesky factorisation passed; spectral condition number, 1.52). This benchmark used a separate working model, with a different marker set and covariance specification, from the original production analyses.

The three implementations used the same candidate IF-BLUP codebase, input files and parameter card. The unfused int2 path processed each right-hand side separately; the fused int2 path processed three together; and the LUT path replaced only the fused forward multiplication with a packed-byte lookup. All runs used the same three-stage PCG solver and Woodbury/Nyström LMP preconditioner with a residualized diagonal (automatically selected core size, 1,901; seed, 42). The final relative tolerance was $10^{-11}$, the absolute tolerance was zero and the iteration limit was 10,000. We used one CPU thread on the same node, without a GPU.

Before timing, we checked the new unfused solve against the original mixed-model equations and verified the identities of the previously validated fused int2 and LUT references. Each timed run reproduced its own reference solution and transformed-variable vector file hashes. The three sequential blocks used the orders U–I–L, I–L–U and L–U–I (U, unfused; I, fused int2; L, fused int2 plus LUT), with a fresh process for each arm. The first block counted toward the three repeats and passed the prespecified checks before the remaining blocks ran. Wall time covered process launch through exit, including input preparation and output, but excluded validation capture and checking. Peak memory was the operating-system high-water RSS of the main process at CLI completion. Time reductions and memory changes were computed within blocks and summarized by their medians.

### Supplementary Results

On one GBLUP working model on an independent Duroc data set (6,467 pigs, 121,714 markers, three traits), with the solver settings and a single CPU thread held fixed, median complete-process wall times were 280.88, 159.77 and 111.08 min for the unfused, fused int2 and fused int2 plus lookup-table (LUT) implementations, respectively (Supplementary Fig. 3a). Relative to the unfused implementation of this same model, the LUT implementation reduced wall time by a paired median of 60.49% (range, 58.63–60.58%; median speedup, 2.53-fold). Fusion alone reduced wall time by 43.14% relative to unfused, and adding the LUT reduced wall time by 30.47% relative to fused int2. All runs met the same convergence tolerance. Peak main-process resident set size (RSS) was approximately 2.67 GiB in each implementation. The median paired change in RSS for LUT versus unfused was −0.34 MiB (range, −0.51 to +1.31 MiB; Supplementary Fig. 3b).

The unfused and fused int2 complete solution and transformed-variable vectors were identical. The LUT solution differed from the unfused solution by $5.73 \times 10^{-11}$ in relative $L_2$ norm (maximum absolute difference, $1.02 \times 10^{-10}$). Independent upper bounds on the original mixed-model-equation relative residual were $2.50934 \times 10^{-11}$ for unfused and fused int2 and $2.55709 \times 10^{-11}$ for LUT, all below the $10^{-8}$ validation threshold.

The three implementations completed in 1,734, 1,734 and 1,724 iterations, respectively. The reported timing benefit is for the full solve, not a fixed-iteration kernel comparison. It does not quantify speedup over the original submitted software.

### Supplementary Figures

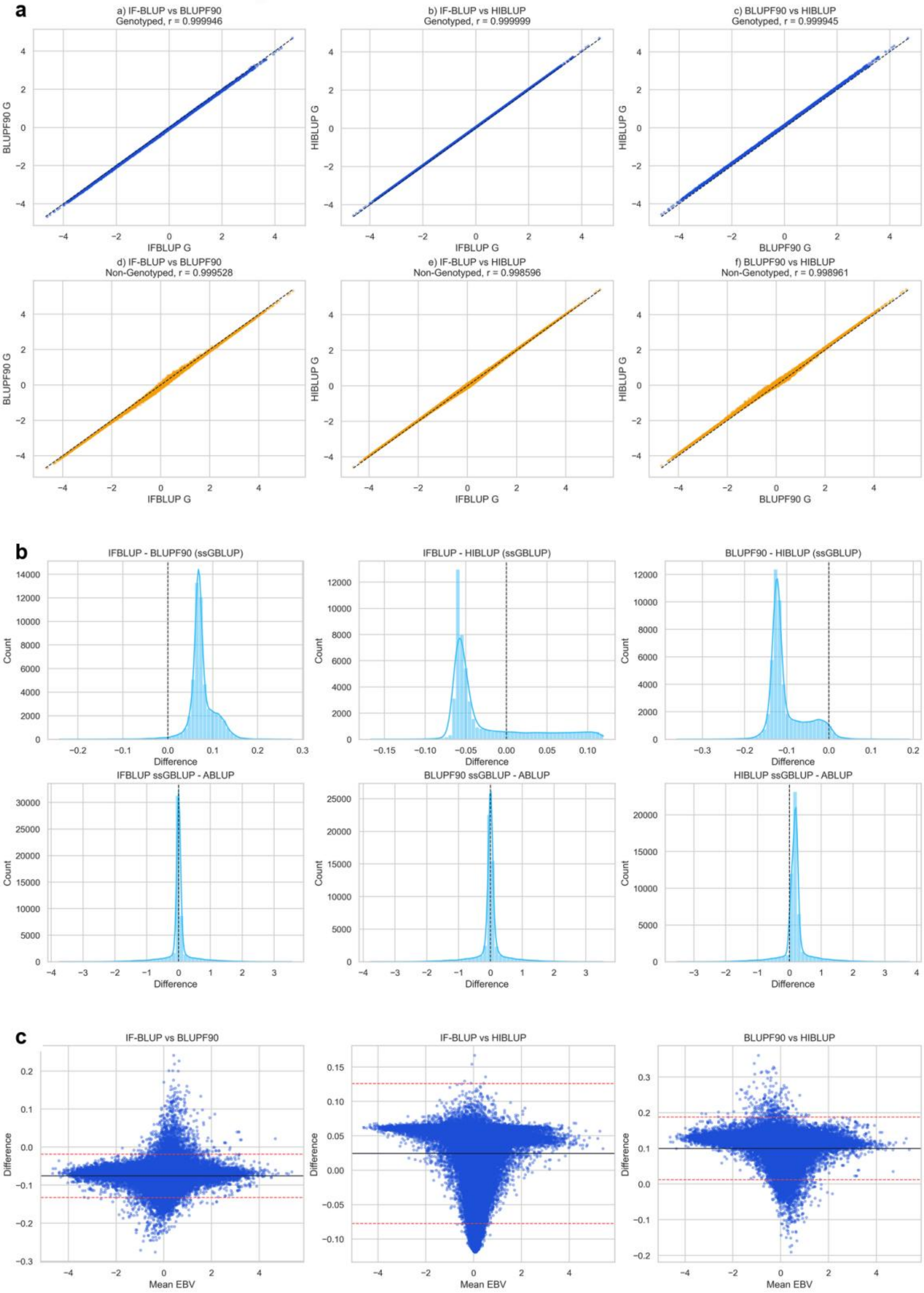


Supplementary Fig. 1. Extended numerical-concordance diagnostics for IF-BLUP, BLUPF90 and HIBLUP. Panels show subgroup pairwise ssGBLUP comparisons, difference distributions and Bland–Altman plots; they assess implementation-level agreement rather than establish algebraic identity.

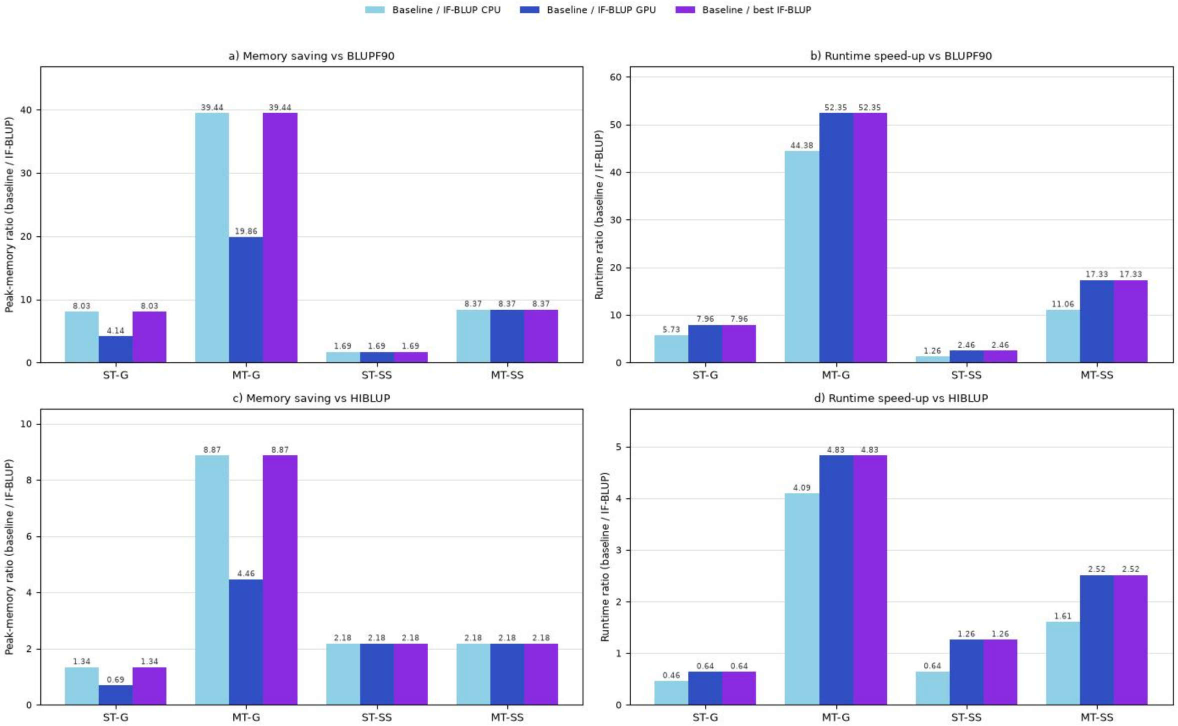



Supplementary Fig. 2. Fold-change advantage of IF-BLUP over BLUPF90 and HIBLUP at 30,000 genotyped animals and 50,000 markers. Bars give the ratio of the baseline value to the IF-BLUP value, computed from the matched 30,000-genotyped-animal runs reported in Supplementary Table 3; ST-G and MT-G denote single-trait and three-trait GBLUP, and ST-SS and MT-SS the corresponding ssGBLUP analyses. a,c, Peak-memory ratios against BLUPF90 and HIBLUP. b,d, Runtime ratios against BLUPF90 and HIBLUP. Within each group the three bars correspond to IF-BLUP on CPU, IF-BLUP on GPU and the better of the two IF-BLUP routes. The largest advantage is the three-trait GBLUP runtime against BLUPF90, at 44.38× on CPU and 52.35× on GPU. Values are specific to the tested configurations.

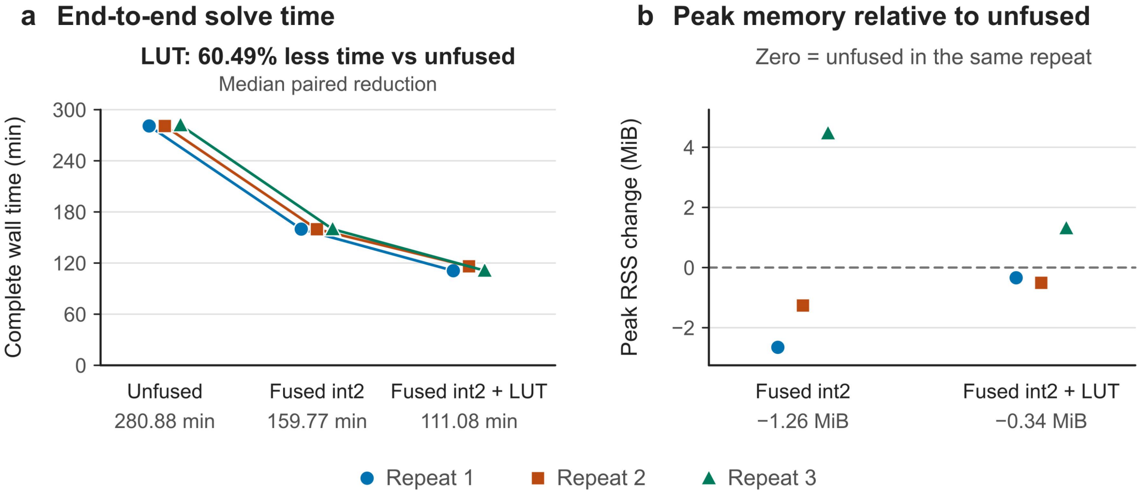



Supplementary Fig. 3. End-to-end performance of three IF-BLUP implementations. The three implementations solved the same frozen GBLUP model on 6,467 Duroc pigs and 121,714 input markers using one CPU thread. a, Complete-process wall time; lines connect runs within the same timing block. Values beneath the labels are arm medians. The 60.49% reduction is the median of the three within-block comparisons of fused int2 plus LUT with the unfused path of the same model. b, Peak main-process RSS differences within each block, calculated as the indicated implementation minus unfused. The dashed line marks no difference; values beneath the labels are paired medians. The three blocks are repeated computations on one dataset, not biological replicates.

### Supplementary Tables

Notation in the supplementary tables. In the Iteration columns, S1, S2 and S3 denote the numbers of iterations performed in the first, second and third preconditioned-conjugate-gradient stages respectively, and Iter is their sum; the same three stages are labelled S1–S3 in the caption of Fig. 5. Entries of / in the Pedigree column indicate that no pedigree coupling was used, and 3-generation denotes a three-generation traced pedigree. Methods sections are numbered M1–M5 and equations are numbered (S1)–(S6).

Supplementary Table 1. Matrix scaling parameters and blending coefficients reported for cross-software numerical-concordance diagnostics of IF-BLUP, BLUPF90 and HIBLUP.

| software | raw g diag mean | raw g offdiag mean | A22 diag mean | A22 offdiag mean | slope alpha | intercept beta | blending |
| --- | --- | --- | --- | --- | --- | --- | --- |
| IFBLUP | 0.9992 | -9.993e-05 | 1.001 | 0.002768 | 0.9991 | 0.002868 | 0.95 G + 0.05 A22 |
| BLUPF90 | 1.001 | 0.003 | 1.001 | 0.003 | 0.999 | 0.003 | 0.95 G + 0.05 A22 |
| HIBLUP | 1 | -0.0001 | 1.001 | 0.001934 | 0.999 | 0.002 | 0.95 G + 0.05 A22 |

Supplementary Table 2. Correlation summary for pairwise ssGBLUP comparisons and within-software G versus A comparisons.

| Comparison | Group | Correlation |
| --- | --- | --- |
| IFBLUP_G vs BLUPF90_G | Total | 0.9997 |
| IFBLUP_G vs HIBLUP_G | Total | 0.9989 |
| BLUPF90_G vs HIBLUP_G | Total | 0.9992 |
| IFBLUP (G vs A) | Total | 0.9231 |
| BLUPF90 (G vs A) | Total | 0.9219 |
| HIBLUP (G vs A) | Total | 0.9207 |
| IFBLUP_G vs BLUPF90_G | Genotyped | 0.9999 |
| IFBLUP_G vs HIBLUP_G | Genotyped | 1 |
| BLUPF90_G vs HIBLUP_G | Genotyped | 0.9999 |
| IFBLUP (G vs A) | Genotyped | 0.7255 |
| BLUPF90 (G vs A) | Genotyped | 0.7253 |
| HIBLUP (G vs A) | Genotyped | 0.7253 |
| IFBLUP_G vs BLUPF90_G | Non-Genotyped | 0.9995 |
| IFBLUP_G vs HIBLUP_G | Non-Genotyped | 0.9986 |
| BLUPF90_G vs HIBLUP_G | Non-Genotyped | 0.999 |
| IFBLUP (G vs A) | Non-Genotyped | 0.9928 |
| BLUPF90 (G vs A) | Non-Genotyped | 0.9916 |
| HIBLUP (G vs A) | Non-Genotyped | 0.9906 |

Supplementary Table 3. Benchmark measurements for IF-BLUP, BLUPF90 and HIBLUP across GBLUP/ssGBLUP, trait settings and population sizes.

| Model | Analysis | n_genotyped | Software/route | Peak memory (GB) | Runtime (s) | Iterations |
| --- | --- | --- | --- | --- | --- | --- |
| GBLUP | Single-trait | 10000 | IF-BLUP CPU | 1.44 | 30 | 86 |
| GBLUP | Single-trait | 20000 | IF-BLUP CPU | 3.35 | 97.62 | 144 |
| GBLUP | Single-trait | 30000 | IF-BLUP CPU | 7.91 | 216.97 | 230 |
| GBLUP | Multi-trait x3 | 10000 | IF-BLUP CPU | 1.5 | 65.82 | 140 |
| GBLUP | Multi-trait x3 | 20000 | IF-BLUP CPU | 3.82 | 171.45 | 188 |
| GBLUP | Multi-trait x3 | 30000 | IF-BLUP CPU | 8 | 317.95 | 226 |
| GBLUP | Single-trait | 10000 | IF-BLUP GPU | 2.96 | 20.97 | 85 |
| GBLUP | Single-trait | 20000 | IF-BLUP GPU | 7.01 | 60.25 | 156 |
| GBLUP | Single-trait | 30000 | IF-BLUP GPU | 15.35 | 156.25 | 231 |
| GBLUP | Multi-trait x3 | 10000 | IF-BLUP GPU | 3.02 | 50.23 | 142 |
| GBLUP | Multi-trait x3 | 20000 | IF-BLUP GPU | 7.25 | 120.52 | 188 |
| GBLUP | Multi-trait x3 | 30000 | IF-BLUP GPU | 15.89 | 269.55 | 231 |
| GBLUP | Single-trait | 10000 | BLUPF90 | 7.5874 | 114.69 | |
| GBLUP | Single-trait | 20000 | BLUPF90 | 22.6822 | 456.62 | |
| GBLUP | Single-trait | 30000 | BLUPF90 | 63.556 | 1242.97 | |
| GBLUP | Multi-trait x3 | 10000 | BLUPF90 | 39.1341 | 1166.93 | |
| GBLUP | Multi-trait x3 | 20000 | BLUPF90 | 156.3015 | 5643.44 | |
| GBLUP | Multi-trait x3 | 30000 | BLUPF90 | 315.5451 | 14111.86 | |
| GBLUP | Single-trait | 10000 | HIBLUP | 1.36 | 8.58 | |
| GBLUP | Single-trait | 20000 | HIBLUP | 4.83 | 38.92 | |
| GBLUP | Single-trait | 30000 | HIBLUP | 10.58 | 99.79 | |
| GBLUP | Multi-trait x3 | 10000 | HIBLUP | 8.07 | 98.23 | |
| GBLUP | Multi-trait x3 | 20000 | HIBLUP | 31.66 | 497.68 | |
| GBLUP | Multi-trait x3 | 30000 | HIBLUP | 70.93 | 1301.63 | |
| ssGBLUP | Single-trait | 10000 | IF-BLUP CPU | 7.82 | 141.56 | 834 |
| ssGBLUP | Single-trait | 20000 | IF-BLUP CPU | 20.27 | 409.96 | 1032 |
| ssGBLUP | Single-trait | 30000 | IF-BLUP CPU | 37.66 | 962.4 | 1142 |
| ssGBLUP | Multi-trait x3 | 10000 | IF-BLUP CPU | 7.74 | 352.35 | 1184 |

| Model | Analysis | n_genotyped | Software/route | Peak memory (GB) | Runtime (s) | Iterations |
|---|---|---|---|---|---|---|
| ssGBLUP | Multi-trait x3 | 20000 | IF-BLUP CPU | 20.29 | 897.95 | 1068 |
| ssGBLUP | Multi-trait x3 | 30000 | IF-BLUP CPU | 37.69 | 1700.32 | 988 |
| ssGBLUP | Single-trait | 10000 | IF-BLUP GPU | 7.74 | 81.39 | 826 |
| ssGBLUP | Single-trait | 20000 | IF-BLUP GPU | 20.27 | 207.46 | 1032 |
| ssGBLUP | Single-trait | 30000 | IF-BLUP GPU | 37.66 | 490.42 | 1156 |
| ssGBLUP | Multi-trait x3 | 10000 | IF-BLUP GPU | 7.76 | 176.42 | 1183 |
| ssGBLUP | Multi-trait x3 | 20000 | IF-BLUP GPU | 20.3 | 443.15 | 1065 |
| ssGBLUP | Multi-trait x3 | 30000 | IF-BLUP GPU | 37.69 | 1085.25 | 989 |
| ssGBLUP | Single-trait | 10000 | BLUPF90 | 7.6254 | 127.67 | |
| ssGBLUP | Single-trait | 20000 | BLUPF90 | 22.7208 | 683.15 | |
| ssGBLUP | Single-trait | 30000 | BLUPF90 | 63.5629 | 1208.19 | |
| ssGBLUP | Multi-trait x3 | 10000 | BLUPF90 | 39.1733 | 1724.3 | |
| ssGBLUP | Multi-trait x3 | 20000 | BLUPF90 | 156.3322 | 8234.39 | |
| ssGBLUP | Multi-trait x3 | 30000 | BLUPF90 | 315.5958 | 18803.15 | |
| ssGBLUP | Single-trait | 10000 | HIBLUP | 75.71 | 277.65 | |
| ssGBLUP | Single-trait | 20000 | HIBLUP | 78.09 | 441.91 | |
| ssGBLUP | Single-trait | 30000 | HIBLUP | 81.99 | 618.92 | |
| ssGBLUP | Multi-trait x3 | 10000 | HIBLUP | 78.69 | 1745.26 | |
| ssGBLUP | Multi-trait x3 | 20000 | HIBLUP | 78.8 | 2217.22 | |
| ssGBLUP | Multi-trait x3 | 30000 | HIBLUP | 82 | 2732.25 | |

Supplementary Table 4. Full fixed-size ratio scan results used to reveal the critical convergence peak.

| Job_ID | c | n_total | n_geno | n_pheno | m | Pedigree | Preconditioner | S1 | S2 | S3 | Iter | Solver_s | Total_s | Mem_GB | RelRes | Plot_Group |
|---|---|---|---|---|---|---|---|---|---|---|---|---|---|---|---|---|
| 2378 | 0.5 | 20000 | 20000 | 20000 | 10000 | / | diag | 35 | 34 | 18 | 87 | 47.09 | 88.98 | 3.69 | 8.88e-07 | fixed_n20000 |
| 2379 | 1.0 | 20000 | 20000 | 20000 | 20000 | / | diag | 87 | 781 | 2018 | 2886 | 921.73 | 981.63 | 3.73 | 9.98e-07 | fixed_n20000 |
| 2380 | 2.0 | 20000 | 20000 | 20000 | 40000 | / | diag | 29 | 27 | 14 | 70 | 23.74 | 100.85 | 3.74 | 8.39e-07 | fixed_n20000 |
| 2381 | 5.0 | 20000 | 20000 | 20000 | 100000 | / | diag | 13 | 10 | 4 | 27 | 11.3 | 176.03 | 3.77 | 9.71e-07 | fixed_n20000 |
| 2382 | 10.0 | 20000 | 20000 | 20000 | 200000 | / | diag | 9 | 6 | 3 | 18 | 5.99 | 340.35 | 3.86 | 7.78e-07 | fixed_n20000 |
| 2383 | 20.0 | 10000 | 10000 | 10000 | 200000 | / | diag | 7 | 4 | 3 | 14 | 1.36 | 95.38 | 1.59 | 3.79e-07 | supplement_only |

Supplementary Table 5. Fixed-ratio scale scan at c = 10.0.

| Job_ID | c | n_total | n_geno | n_pheno | m | Pedigree | Preconditioner | S1 | S2 | S3 | Iter | Solver_s | Total_s | Mem_GB | RelRes |
|---|---|---|---|---|---|---|---|---|---|---|---|---|---|---|---|
| 2385 | 10.0 | 5000 | 5000 | 5000 | 50000 | / | diag | 9 | 6 | 3 | 18 | 1.0 | 11.0 | 0.63 | 7.31e-07 |
| 2384 | 10.0 | 10000 | 10000 | 10000 | 100000 | / | diag | 9 | 6 | 3 | 18 | 2.13 | 50.76 | 1.52 | 7.04e-07 |
| 2382 | 10.0 | 20000 | 20000 | 20000 | 200000 | / | diag | 9 | 6 | 3 | 18 | 5.99 | 340.35 | 3.86 | 7.78e-07 |

Supplementary Table 6. Repeated runs at the critical ratio c = 1.0.

| Job_ID | Run_Label | c | n_total | n_geno | n_pheno | m | Pedigree | Preconditioner | S1 | S2 | S3 | Iter | Solver_s | Total_s | Mem_GB | RelRes |
|---|---|---|---|---|---|---|---|---|---|---|---|---|---|---|---|---|
| 2379 | diag-2379 | 1.0 | 20000 | 20000 | 20000 | 20000 | / | diag | 87 | 781 | 2018 | 2886 | 921.73 | 981.63 | 3.73 | 9.98e-07 |
| 2368 | APY-2368 | 1.0 | 20000 | 20000 | 20000 | 20000 | / | APY | 60 | 560 | 1305 | 1925 | 981.08 | 1034.54 | 5.03 | 9.99e-07 |
| 2386 | APY-2386 | 1.0 | 20000 | 20000 | 20000 | 20000 | / | APY | 60 | 560 | 1305 | 1925 | 617.15 | 661.71 | 5.05 | 9.99e-07 |

Supplementary Table 7. GBLUP and ssGBLUP comparison across c.

| Job_ID | Model | c | m | n_total | n_geno | n_pheno | S1 | S2 | S3 | Iter | Solver_s | Total_s | Mem_GB | RelRes |
|---|---|---|---|---|---|---|---|---|---|---|---|---|---|---|
| 2409 | GBLUP | 0.1 | 640 | 6400 | 6400 | 6400 | 9 | 10 | 5 | 24 | 2.67 | 3.74 | 0.92 | 9.32e-07 |
| 2410 | ssGBLUP | 0.1 | 640 | 24400 | 6400 | 6400 | 51 | 55 | 24 | 130 | 8.29 | 20.24 | 2.1 | 8.64e-07 |
| 2411 | GBLUP | 0.25 | 1600 | 6400 | 6400 | 6400 | 10 | 11 | 6 | 27 | 2.29 | 3.47 | 0.9 | 6.31e-07 |
| 2412 | ssGBLUP | 0.25 | 1600 | 24400 | 6400 | 6400 | 44 | 46 | 23 | 113 | 8.02 | 21.0 | 2.11 | 7.73e-07 |
| 2396 | GBLUP | 0.5 | 3200 | 6400 | 6400 | 6400 | 25 | 21 | 10 | 56 | 4.78 | 6.49 | 0.91 | 7.46e-07 |
| 2400 | ssGBLUP | 0.5 | 3200 | 24400 | 6400 | 6400 | 43 | 45 | 23 | 111 | 9.75 | 22.15 | 2.12 | 8.52e-07 |
| 2413 | GBLUP | 0.75 | 4800 | 6400 | 6400 | 6400 | 18 | 68 | 43 | 129 | 8.3 | 10.11 | 0.91 | 9.91e-07 |
| 2414 | ssGBLUP | 0.75 | 4800 | 24400 | 6400 | 6400 | 43 | 46 | 22 | 111 | 8.89 | 20.76 | 2.1 | 8.23e-07 |
| 2397 | GBLUP | 1.0 | 6400 | 6400 | 6400 | 6400 | 30 | 130 | 176 | 336 | 16.73 | 19.09 | 0.9 | 9.47e-07 |
| 2401 | ssGBLUP | 1.0 | 6400 | 24400 | 6400 | 6400 | 43 | 45 | 24 | 112 | 9.19 | 22.18 | 2.12 | 6.26e-07 |
| 2398 | GBLUP | 2.0 | 12800 | 6400 | 6400 | 6400 | 22 | 112 | 112 | 246 | 17.72 | 21.63 | 0.92 | 8.92e-07 |
| 2402 | ssGBLUP | 2.0 | 12800 | 24400 | 6400 | 6400 | 42 | 45 | 23 | 110 | 8.97 | 23.11 | 2.14 | 9.88e-07 |
| 2399 | GBLUP | 4.0 | 25600 | 6400 | 6400 | 6400 | 22 | 91 | 104 | 217 | 12.84 | 19.15 | 0.88 | 9.6e-07 |
| 2403 | ssGBLUP | 4.0 | 25600 | 24400 | 6400 | 6400 | 42 | 45 | 22 | 109 | 8.76 | 25.31 | 2.1 | 9.12e-07 |
| 2362 | GBLUP | 7.76 | 49656 | 6400 | 6400 | 6400 | 16 | 91 | 103 | 210 | 10.27 | 22.58 | 0.94 | 9.15e-07 |
| 2363 | ssGBLUP | 7.76 | 49656 | 24400 | 6400 | 6400 | 41 | 43 | 36 | 120 | 8.36 | 33.11 | 2.17 | 9.74e-07 |

Supplementary Table 8. Preconditioner comparison at representative ratios.

| Job_ID | c | m | n_total | n_geno | n_pheno | Pedigree | Preconditioner | S1 | S2 | S3 | Iter | Solver_s | Total_s | Mem_GB | RelRes |
|---|---|---|---|---|---|---|---|---|---|---|---|---|---|---|---|
| 2404 | 0.5 | 3200 | 24400 | 6400 | 6400 | 3gen | diag | 111 | 128 | 58 | 297 | 16.38 | 28.82 | 2.13 | 9.9e-07 |
| 2400 | 0.5 | 3200 | 24400 | 6400 | 6400 | 3gen | APY | 43 | 45 | 23 | 111 | 9.75 | 22.15 | 2.12 | 8.52e-07 |
| 2405 | 1.0 | 6400 | 24400 | 6400 | 6400 | 3gen | diag | 92 | 94 | 43 | 229 | 15.26 | 28.39 | 2.09 | 9.67e-07 |
| 2401 | 1.0 | 6400 | 24400 | 6400 | 6400 | 3gen | APY | 43 | 45 | 24 | 112 | 9.19 | 22.18 | 2.12 | 6.26e-07 |
| 2365 | 7.76 | 49656 | 24400 | 6400 | 24400 | 3gen | diag | 106 | 98 | 25 | 229 | 16.85 | 44.61 | 2.17 | 9.54e-07 |
| 2364 | 7.76 | 49656 | 24400 | 6400 | 24400 | 3gen | APY | 51 | 56 | 24 | 131 | 14.21 | 41.07 | 2.17 | 7.53e-07 |

Supplementary Table 9. Parameter reference for the ratio series. Note. The tabulated values are idealized Marchenko–Pastur spectral reference values, not measured condition numbers of the fitted working matrices. With $\gamma = \min(m, n\_geno)/\max(m, n\_geno)$, MP_kappa_raw is $((1 + \sqrt{\gamma})/(1 - \sqrt{\gamma}))^2$, the condition number of the limiting Marchenko–Pastur spectrum of a marker kernel with that aspect ratio. MP_kappa_alpha1 applies the same ratio after adding one to both spectral edges, corresponding to a unit ridge on the standardized kernel. Zero_Eigen_Count is the theoretical rank deficiency $\max(0, n\_geno - m)$ of the raw kernel, not a numerically computed eigenvalue count. The $\infty$ entry at $c = 1.0$ is therefore the singular limit of the idealized spectrum, not a singular fitted matrix.

| c | m | n_geno | n_total_ssGBLUP | n_pheno | Zero_Eigen_Count | gamma | MP_kappa_raw | MP_kappa_alpha1 | Pedigree_Depth |
| --- | --- | --- | --- | --- | --- | --- | --- | --- | --- |
| 0.1 | 640 | 6400 | 24400 | 6400 | 5760 | 0.1 | 3.7 | 1.86 | 3gen |
| 0.25 | 1600 | 6400 | 24400 | 6400 | 4800 | 0.25 | 9.0 | 2.6 | 3gen |
| 0.5 | 3200 | 6400 | 24400 | 6400 | 3200 | 0.5 | 34.0 | 3.6 | 3gen |
| 0.75 | 4800 | 6400 | 24400 | 6400 | 1600 | 0.75 | 194.0 | 4.4 | 3gen |
| 1.0 | 6400 | 6400 | 24400 | 6400 | 0 | 1.0 | ∞ | 5.0 | 3gen |
| 2.0 | 12800 | 6400 | 24400 | 6400 | 0 | 0.5 | 34.0 | 3.6 | 3gen |
| 4.0 | 25600 | 6400 | 24400 | 6400 | 0 | 0.25 | 9.0 | 2.6 | 3gen |
| 7.76 | 49656 | 6400 | 24400 | 6400 | 0 | 0.129 | 4.5 | 2.01 | 3gen |

Supplementary Table 10. ABLUP baseline and full-phenotype extension results.

| Job_ID | Model | c | m | n_total | n_geno | n_pheno | Pedigree | Preconditioner | S1 | S2 | S3 | Iter | Solver_s | Total_s | Mem_GB | RelRes | Scenario |
| --- | --- | --- | --- | --- | --- | --- | --- | --- | --- | --- | --- | --- | --- | --- | --- | --- | --- |
| 2406 | ABLUP | | | 24400 | 0 | 24400 | 3-generation | — | 14 | 13 | 6 | 33 | 0.07 | 4.43 | 0.25 | 9.85e-07 | ABLUP full pheno |
| 2407 | ssGBLUP | 0.5 | 3200.0 | 24400 | 6400 | 24400 | 3-generation | APY | 52 | 56 | 22 | 130 | 10.09 | 22.36 | 2.12 | 9.69e-07 | ssGBLUP c=0.5 full pheno |
| 2408 | ssGBLUP | 1.0 | 6400.0 | 24400 | 6400 | 24400 | 3-generation | APY | 56 | 59 | 25 | 140 | 10.11 | 24.04 | 2.12 | 9.22e-07 | ssGBLUP c=1.0 full pheno |

Supplementary Table 11. Three extreme simulated workload measurements under implicit CPU execution.

| Scenario | Model | Pedigree records | Phenotyped individuals | Genotyped individuals | Markers | c=m/n_geno | Method | Runtime (s) | Runtime (h) | Peak memory (reported) | Iterations |
| --- | --- | --- | --- | --- | --- | --- | --- | --- | --- | --- | --- |
| Human-disease-scale simulation | GBLUP | / | 500,000 | 500,000 | 1,000,000 | 2.0 | Implicit CPU | 259,273.89 | 72.02 | 149.87 GB | 356 |
| Dairy-cattle-scale simulation | ssGBLUP | 2,300,000 | 2,300,000 | 1,600,000 | 60,000 | 0.0375 | Implicit CPU | 102,420.00 | 28.45 | 510.62 GB | 2,090 |
| China national-pig-system-scale simulation | ssGBLUP (two-trait) | 2,346,123 | 773,528 (two-trait) | 75,532 | 43,832 | 0.580 | Implicit CPU | 8,828 | 2.45 | 326.0 GB | 2,211 |

Supplementary Table 12. Fixed-marker single-trait GBLUP scaling check with 50,000 SNPs.

| n_geno | SNPs | c=m/n_geno | Backend | Peak memory (GB) | Runtime (s) | Runtime (h) | PCG iter. | Status / note |
| --- | --- | --- | --- | --- | --- | --- | --- | --- |
| 20,000 | 50,000 | 2.50 | Implicit CPU | 1.09 | 574.65 | 0.16 | NR | Completed |
| 20,000 | 50,000 | 2.50 | Implicit GPU | 2.46 | 251.78 | 0.07 | NR | Completed |
| 40,000 | 50,000 | 1.25 | Implicit CPU | 1.85 | 3,052.58 | 0.85 | NR | Completed |
| 40,000 | 50,000 | 1.25 | Implicit GPU | 4.57 | 703.62 | 0.20 | NR | Completed |
| 80,000 | 50,000 | 0.625 | Implicit CPU | 3.34 | 5,830.42 | 1.62 | NR | Completed |
| 80,000 | 50,000 | 0.625 | Implicit GPU | 7.77 | 1,937.71 | 0.54 | NR | Completed |
| 160,000 | 50,000 | 0.312 | Implicit CPU | 6.09 | 11,138.18 | 3.09 | NR | Completed |
| 160,000 | 50,000 | 0.312 | Implicit GPU | 14.17 | 3,169.79 | 0.88 | NR | Completed |
| 320,000 | 50,000 | 0.156 | Implicit CPU | 12.26 | 108,147.07 | 30.04 | NR | Completed |
| 320,000 | 50,000 | 0.156 | Implicit GPU | 26.50 | 25,286.46 | 7.02 | NR | Completed |
| 640,000 | 50,000 | 0.078 | Implicit CPU | 24.59 | 202,659.39 | 56.29 | NR | Completed |
| 640,000 | 50,000 | 0.078 | Implicit GPU | 50.27 | 67,303.34 | 18.70 | NR | Completed |
| 1,280,000 | 50,000 | 0.039 | Implicit CPU | 49.18 | not completed | | NR | Not completed; peak memory only |
| 1,280,000 | 50,000 | 0.039 | Implicit GPU | 98.54 | 133,427.25 | 37.06 | NR | Completed |

SNP number was fixed at 50,000 while the number of genotyped animals increased from 20,000 to 1,280,000. This fixed-marker check differs from the pedigree-coupled ssGBLUP stress test reported in the main text. Here, the animal-space dimension expanded without additional marker support and was evaluated as a genomic-only GBLUP scaling boundary. Results are reported as an engineering check rather than as the primary convergence pattern of IF-BLUP. NR, not recorded. The incomplete CPU run at 1,280,000 genotyped animals reflected hardware and backend limitations; only peak memory was recorded.

Supplementary Table 13. Sichuan subset construction for the cross-software comparison.

| Component | Selection or allocation rule | Count | Purpose or notes |
| --- | --- | --- | --- |
| Full production dataset | Sichuan 15-year, 42-breeding-farm source dataset | 1.25 million phenotypic-pedigree records; 84,625 genotyped pigs | Centrally assembled source data scale; not the all-tool benchmark input |
| Genotype subset | Fixed genotype sampling from the genotyped core | 30,000 genotyped animals | Fixed for the matched comparison |
| Phenotype subset | Fixed phenotype sampling with partial genotype overlap | 30,000 phenotyped animals | 18,000 overlapped the genotype subset; 12,000 were non-genotyped phenotyped animals |
| Pedigree tracing | Three-generation ancestor tracing from selected animals | 283,412 pedigree records | Common predicted individuals for pairwise EBV comparison |
| Traits | Shared three-trait ssGBLUP model | D100, BF, TNB | Used for IF-BLUP, HIBLUP, and BLUPF90 |

Supplementary Table 14. Sichuan subset software run outcomes under the shared three-generation pedigree-traced design.

| Software | Pedigree construction | Pedigree records / common predicted individuals | Status | Wall time (min) | Peak memory (GB) | Key note |
| --- | --- | --- | --- | --- | --- | --- |
| IF-BLUP | 3-generation traced | 283,412 | Success | 8.00 | 15.10 | Fastest; lowest memory |
| HIBLUP | 3-generation traced | 283,412 | Success | 44.62 | 601.00 | Highest peak memory |
| BLUPF90 | 3-generation traced | 283,412 | Success | 58.17 | 82.00 | Longest wall time |

Supplementary Table 15. Fig. 2 pairwise EBV agreement and regression metrics across 283,412 common predicted individuals.

| Pair | Trait | Code | N | Pearson r | RMSE | Slope | Intercept |
|---|---|---|---|---|---|---|---|
| IF-BLUP vs HIBLUP | days to 100 kg | D100 | 283,412 | 0.999681 | 0.012972 | 0.990891 | -0.001172 |
| IF-BLUP vs HIBLUP | backfat thickness | BF | 283,412 | 0.999639 | 0.015032 | 0.991673 | -0.000955 |
| IF-BLUP vs HIBLUP | total piglets born | TNB | 283,412 | 0.999749 | 0.006379 | 0.987429 | -0.000829 |
| IF-BLUP vs BLUPF90 | days to 100 kg | D100 | 283,412 | 0.978570 | 0.100049 | 0.949887 | 0.004595 |
| IF-BLUP vs BLUPF90 | backfat thickness | BF | 283,412 | 0.977873 | 0.112532 | 0.948166 | -0.002712 |
| IF-BLUP vs BLUPF90 | total piglets born | TNB | 283,412 | 0.981003 | 0.048340 | 0.949302 | -0.000577 |
| HIBLUP vs BLUPF90 | days to 100 kg | D100 | 283,412 | 0.978669 | 0.098933 | 0.958410 | 0.005718 |
| HIBLUP vs BLUPF90 | backfat thickness | BF | 283,412 | 0.978006 | 0.111199 | 0.955913 | -0.001799 |
| HIBLUP vs BLUPF90 | total piglets born | TNB | 283,412 | 0.981029 | 0.047598 | 0.961172 | 0.000220 |

Supplementary Table 16. Fig. 2 resource-consumption data.

| Software | Runtime (min) | Peak memory (GB) |
|---|---|---|
| IFBLUP | 8.00 | 15.10 |
| HIBLUP | 44.62 | 601.00 |
| BLUPF90 | 58.17 | 82.00 |
